# Kinetic coupling of eIF3, eIF1, and eIF5 controls start codon selection

**DOI:** 10.64898/2026.12.01.770634

**Authors:** Brennan Ashwood, Victoria Stalls, Nicholas A. Ide, Riley C. Gentry, Meghna Maiti, Ruben L. Gonzalez

**Author notes:** To whom correspondence should be addressed: Ruben L. Gonzalez Jr.

## Abstract

During translation initiation, the ribosomal pre-initiation complex (PIC) must select the start codon with high fidelity. Eukaryotic initiation factor (eIF) 1 and eIF5 have counteracting roles in start-codon selection. eIF3 enhances selection stringency through proposed interactions with eIF1 and eIF5, but how it regulates their binding to the PIC remains unclear. Using single-molecule fluorescence imaging with a reconstituted *Saccharomyces cerevisiae* system, we show that eIF3 promotes changes in the PIC that permit reversible eIF1 binding upon start-codon recognition while minimally affecting eIF5 binding. In turn, eIF3 binding is severely destabilized in response to start-codon recognition and subsequent GTP hydrolysis by eIF2•GTP. Together, these findings provide a molecular basis for the enhanced stringency of start-codon selection conferred by eIF3 and show how the stability of its association with the PIC changes as the complex progresses toward late stages of initiation.

## Introduction

Translation initiation is often modulated to regulate gene expression by controlling the frequency and accuracy with which small ribosomal (40S) subunits bind to messenger RNA (mRNA) and select the proper start codon.^1–3^ The processes by which the 40S subunit initially pauses at a start codon (start-codon recognition) and then undergoes a series of changes to commit to that codon (start-codon selection) are highly stringent in eukaryotes,^4^ as protein synthesis usually initiates from an AUG start codon rather than codons containing one or more mismatches with the initiator transfer RNA (Met-tRNA_i_).^5–8^ Such stringency is only partially explained by the energetics of pairing between the Met-tRNA_i_ anticodon and the mRNA codon.^7,9,10^ Instead, several eukaryotic initiation factors (eIFs), the 40S subunit, and Met-tRNA_i_ cooperate as part of a pre-initiation complex (PIC) to regulate start-codon recognition and selection.^2–4,11–18^ Changes in particular eIF abundance and activity can therefore dysregulate the stringency of start-codon selection.^12,19,20^ While these changes can alter translation efficiency globally, they can also modulate protein identity and levels in the ∼15% of *Saccharomyces cerevisiae* and ∼50% of human mRNAs that contain upstream AUG-initiated open reading frames (uORFs) in the 5′ untranslated region (UTR).^2,5,21^ As a result, regulation of start-codon-selection stringency is key to translating specific proteins under cellular stress and contributes to disease in mammals.^2,16,22,23^

The complexity of start-codon selection has precluded a mechanistic understanding of the contributions of each component and the potential cooperativity among them, even though the process is one of the most heavily studied aspects of translation initiation. At minimum, essential factors eIF1, eIF1A, eIF5, eIF2, eIF3, Met-tRNA_i_, and the 40S subunit all critically impact the fidelity and regulation of start-codon selection *in vivo*.^12,13,15–18,20,24–28^ Biochemical and structural studies indicate that successful start-codon selection requires the PIC to undergo a series of eIF-mediated compositional and conformational changes.^11,14,29–41^ Within this process, the competing functions of eIF1 and eIF5 in start-codon selection are perhaps best established.^12,14,22,32,34,40^ eIF1 enhances the stringency of start-codon selection by destabilizing full accommodation of Met-tRNA_i_ on the PIC, promoting PIC scanning along the 5′ UTR of the mRNA.^12,14,22,34,40,42^ eIF5 directly competes with eIF1 for binding to the 40S subunit.^32,34^ Upon binding, eIF5 stimulates GTP hydrolysis and inorganic phosphate (P_i_) release from eIF2•GTP. P_i_ release is considered the first irreversible step of start-codon selection.^38^ Therefore, eIF5 generally reduces the stringency of start-codon selection^12,40^, and mammalian cells have been shown to regulate its stringency during the cell cycle by modulating the relative cytosolic concentrations of eIF1 and eIF5.^22^

Among the PIC components, the mechanisms by which the multi-subunit complex eIF3 contributes to start-codon selection are arguably the least understood. eIF3 is essential for translation initiation and is proposed to play roles in loading mRNA into the PIC, scanning of the PIC along the 5′ UTR of the mRNA, start-codon recognition and selection, and translation elongation and reinitiation.^12,13,19,24,34,43–53^ Genetic, biochemical, and structural data show that eIF3 directly interacts with several components, including the 40S subunit, mRNA, eIF1, eIF5, and eIF2, to regulate start-codon selection.^12,13,24,29,33,34,53–59^ In particular, the eIF3c subunit is reported to bind both eIF1 and eIF5, and mutations in these binding domains and knockdown of eIF3c modulate the stringency of start-codon selection in yeast and human cells.^12,13,24,59,60^ Overexpression of eIF1 or eIF5 can rescue or exacerbate these phenotypes, respectively.^12^ These findings suggest that eIF3 increases start-codon-selection stringency through direct effects on eIF1 and eIF5 at the start codon. However, challenges in directly probing and biochemically manipulating eIF3 have precluded investigations into how eIF3 affects eIF1 and eIF5 and whether it contributes to start-codon selection via alternative interactions with the PIC. It is also unclear if and how the binding stability and conformation of eIF3 change during start-codon selection and whether these changes contribute to the proposed roles of eIF3 in the late stages of translation initiation and early phases of elongation.^47,49,52,61^

To determine whether and how the functions of eIF3, eIF1, and eIF5 are coupled during start-codon selection, we utilized a reconstituted *S. cerevisiae* translation initiation system and developed a series of single-molecule fluorescence imaging assays to directly monitor eIF1, eIF5, and eIF3 binding to and dissociation from the PIC. To overcome longstanding limitations in the biochemical manipulation of eIF3, we employed a biochemically active recombinant eIF3 complex reconstituted from individual subunits^57,62,63^, enabling control of eIF3 composition and real-time monitoring of its effects on the PIC. We reveal that eIF3 permits reversible eIF1 binding at the start codon while having minimal effect on eIF5. These results provide a molecular basis for the enhanced stringency of start-codon selection conferred by eIF3. In contrast to previous models^11,24,38^, we find that start-codon recognition and dissociation of eIF1 gate binding of eIF5 to the PIC and subsequent GTP hydrolysis by eIF2•GTP. This exchange of stable PIC binding by eIF1 for eIF5 agrees with recent work using a reconstituted human system,^14^ and our results reveal that eIF3 asymmetrically alters this exchange. In turn, eIF3 binding itself is severely destabilized upon start-codon recognition and eIF5-induced GTP hydrolysis, providing direct insight into how eIF3 may function in the late stages of translation initiation and early phases of elongation. Furthermore, we show that these properties of eIF1, eIF5, and eIF3 strongly depend on start-codon identity, demonstrating how compositional and conformational changes in the PIC underlie discrimination against alternative start codons.

## Results

### A biochemically active single-molecule imaging system for eIF1, eIF5, and eIF3

To examine at what stages and how eIF3, eIF1, and eIF5 are coupled during start-codon selection, it is necessary to directly track each factor in real time. Therefore, we developed single-molecule fluorescence colocalization and fluorescence resonance energy transfer (smFRET) signals to monitor the kinetics of eIF1, eIF5, and eIF3 binding to and dissociation from the PIC in real time. To generate these signals, we created site-specific, fluorophore-labeled variants of *S. cerevisiae* eIF1, eIF5, eIF3, initiator tRNA (Met-tRNA_i_), and 40S subunits (Extended Data Fig. 1a). We validated the function of Cy3-labeled eIF1 (Cy3-eIF1), Cy5-labeled eIF3b (Cy5-eIF3b), Cy3-labeled Met-tRNA_i_ (Cy3-Met-tRNA_i_), and Cy3-labeled 40S (Cy3-40S) subunits using an established native gel-shift assay,^46,57,64^ demonstrating that each fluorophore-labeled component stimulates cap-dependent mRNA recruitment with similar efficiency as the respective WT counterpart (Extended Data Figs. 1b-d). Furthermore, eIF3 containing Cy5-eIF3b bound the PIC with affinity similar to the WT complex (Extended Data Fig. 1e). As reported previously,^11^ Cy5-eIF5 stimulates GTP hydrolysis by eIF2•GTP with the same efficiency as the WT factor (Extended Data Fig. 2).

We performed single-molecule fluorescence experiments using wide-field total internal reflection fluorescence microscopy, enabling extraction of time trajectories for hundreds of individual surface-tethered molecules in a single measurement. For all experiments, we sparsely tethered either unlabeled or Cy5-labeled, uncapped model mRNAs containing 3′ biotin to the surface of a quartz slide passivated with a mixture of methoxy-terminated and biotin-terminated polyethylene glycol (PEG) via a biotin-streptavidin-biotin bridge (Fig. 1a). All experiments were performed in flowcells such that particular factors could be readily removed or introduced into the reaction solution. Cap-dependent mRNA recruitment requires eIF3;^46,57,64^ therefore, we utilized uncapped model mRNAs throughout this study to enable direct comparison of processes with and without eIF3. These mRNAs have minimal propensity to form secondary structure, and these sequences or similar mRNAs have been used extensively in studies of translation initiation.^11,42,46,64–67^

**Figure 1.**
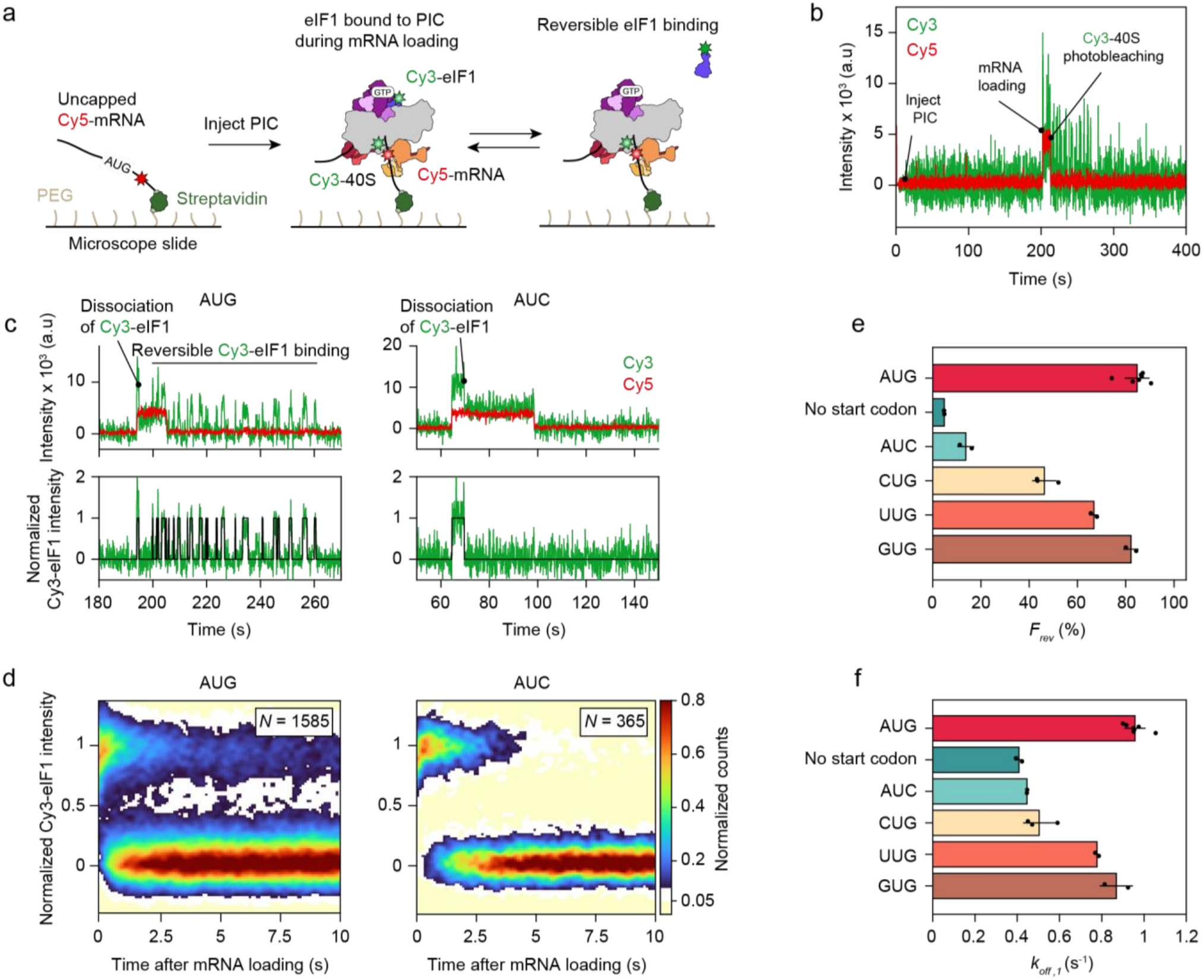
eIF1 reversibly binds the PIC upon start-codon recognition. **a**, Schematic of the single-molecule fluorescence experiment used to monitor eIF1 binding to the PIC in real-time upon mRNA loading and start-codon recognition. Coarse proximity between the PIC and start codon is tracked via fluorescence resonance energy transfer (FRET) from Cy3-40S to Cy5-mRNA. Binding of Cy3-eIF1 to the PIC is tracked via fluorescence colocalization with the FRET signal. **b**, Representative Cy3 and Cy5 emission trajectories from an experiment where a PIC solution containing 10 nM Cy3-eIF1 and 10 nM Cy3-40S subunits, but lacking eIF5, was stopped-flow injected into a flowcell containing Cy5-mRNA with an AUG start codon. Loading of the mRNA into the PIC at ∼200 s leads to FRET between the Cy3-40S subunit and Cy5-mRNA. Transient fluctuations in Cy3 intensity correspond to reversible binding of Cy3-eIF1 to the PIC. **c**, Zoomed-in views of trajectories following mRNA loading for mRNAs containing an (left) AUG or (right) AUC start codon. The bottom panels show the normalized Cy3-eIF1 signal isolated from the raw data (see Methods) and fit to a two-state hidden Markov model (HMM, black line). With an AUC start codon, Cy3-eIF1 does not reversibly bind the PIC after initial dissociation. **d,** Histograms generated from Cy3-eIF1 signals across all trajectories (*N*) and synchronized to the time of mRNA loading for mRNAs with an (left) AUG or (right) AUC start codon. **e,** Percentage of trajectories with mRNA loading where reversible Cy3-eIF1 bind is detected (*F_rev_*) for mRNAs containing different start codons. Reversible Cy3-eIF1 binding is defined as having >3 total binding events in a trajectory. **f,** Rate of the initial Cy3-eIF1 dissociation event following mRNA loading (*k_off,1_*) for mRNAs with different start codons. In **e** and **f**, error bars correspond to the standard deviation across *r* independent replicates. *r* = 7 (AUG), *r* = 2 (No start codon), *r* = 2 (AUC), *r* = 3 (CUG), *r* = 2 (UUG), *r* = 2 (GUG).

### Start-codon recognition triggers changes in the PIC that permit reversible eIF1 binding

We examined the early phases of start-codon selection by tracking eIF1 dissociation from the PIC upon mRNA loading.^11,14,40^ During each experiment, a PIC solution containing equimolar Cy3-40S and Cy3-eIF1 was injected into a flowcell containing surface-tethered Cy5-mRNA (Fig. 1a). mRNA loading by the PIC manifests as a stable burst of both Cy3 and Cy5 emission (Fig. 1b), which is produced by FRET between Cy3-40S labeled at the C-terminus of uS5 and Cy5-mRNA labeled 20 nts downstream of the start codon with a mean FRET efficiency (E_FRET_) of ∼0.5. FRET was always observed within the same 100 ms frame that mRNA loading was detected. Fluctuations in Cy3 intensity after mRNA loading resulted from reversible colocalization of Cy3-eIF1 with the PIC. Identical eIF1 binding and dissociation kinetics were observed using an smFRET signal between Cy3-labeled Met-tRNA_i_ and Cy5-eIF1 (Extended Data Fig. 3). After start-codon recognition, Cy3-eIF1 first dissociated from the PIC with a rate constant of *k_off,1_* ≥ 0.96±0.05 s^-1^ and continued to reversibly bind to and dissociate from the PIC with rate constants of *k_a_* = 42±3 μM^-1^ s^-1^ and *k_off_* ≥1.3±0.1 s^-1^, respectively (Extended Data Fig. 4a). Reversible Cy3-eIF1 binding was undetected beyond ∼1 min due to photodegradation mediated by Cy3 excitation (See Methods and Extended Data Figs. 4a-d).

The fraction of PICs exhibiting reversible Cy3-eIF1 binding strongly depended on the presence and identity of the start codon, indicating that start-codon recognition triggers changes in the PIC that permit reversible Cy3-eIF1 binding. mRNAs lacking a start codon or containing the poorly selected AUC start codon showed PIC binding that was stable on our observation timescales, albeit at a lower frequency, as reported in previous studies.^7,14,67^ However, Cy3-eIF1 did not reversibly bind the PIC on these mRNAs (Figs. 1c-e). Instead, the lifetime of the initially-bound Cy3-eIF1 was extended by ≥2-fold (Fig. 1f), consistent with previous ensemble and single-molecule measurements in reconstituted *S. cerevisiae* and human systems, respectively.^14,40^ Approximately 30% of PICs still contained Cy3-eIF1 when moving to a new field of view (Extended Data Figs. 4e-g), suggesting minutes-long binding of Cy3-eIF1 in a minor fraction of PIC complexes. In contrast to mRNAs containing AUC or no start codon, we observed reversible Cy3-eIF1 binding in a large fraction of PICs bound to mRNA containing a CUG, UUG, or GUG start codon (Figs. 1e,f). These codons promote the highest translation efficiency among near-cognate start codons,^7,8^ further supporting a link between start-codon recognition and the PIC state that permits reversible eIF1 binding.

### eIF3 promotes the PIC state that permits reversible eIF1 binding

eIF3 has been proposed to stabilize eIF1 binding to the PIC^12,13,24,33,34,53–56^; therefore, we questioned whether eIF3 modulates Cy3-eIF1 binding upon start-codon recognition. We found that eIF3 is required for Cy3-eIF1 to reversibly bind the PIC after start-codon recognition (Figs. 2a,b). Without eIF3, only <5% of trajectories exhibited reversible Cy3-eIF1 binding at an AUG codon. Furthermore, only ∼50% of trajectories showed detectable Cy3-eIF1 binding at the time of mRNA loading (Figs. 2c,d). The number of mRNA loading events lacking detectable Cy3-eIF1 is still ∼6-fold greater than the number of loading events detected when Cy3-eIF1 is omitted from the reaction (Supplementary Table 1). This finding, together with the observation that >95% of mRNA loading events contained Cy3-eIF1 in the presence of eIF3, suggests that when undetected, Cy3-eIF1 is bound to the PIC during mRNA loading but dissociates too quickly to be captured in a single 100-ms frame. Together, these results indicate that eIF3 promotes a PIC state that stabilizes eIF1 binding and permits its reversible binding upon start-codon recognition. This effect of eIF3 on the PIC and eIF1 likely underpins its enhancement of stringency in start-codon selection *in vivo*.^12,13^

**Figure 2.**
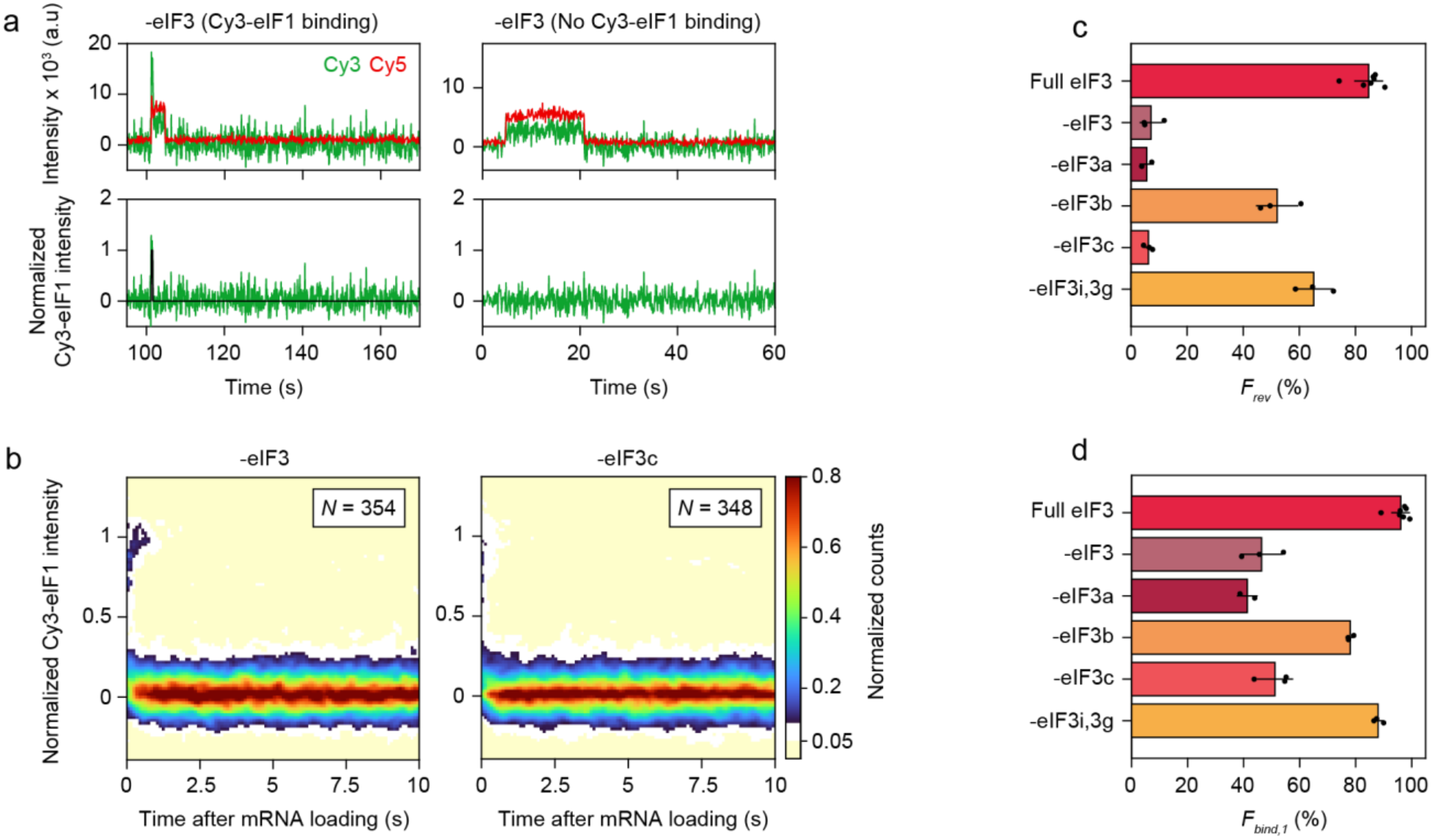
eIF3 is required for reversible Cy3-eIF1 binding of the PIC at the start codon. **a**, Representative trajectories from the same type of experiment as in Fig. 1 with an AUG start codon, but with PICs lacking eIF3. Trajectories are observed (left) with and (right) without detection of Cy3-eIF1 during mRNA loading. **b,** Histograms generated from Cy3-eIF1 signals across *N* trajectories and synchronized to the time of mRNA loading, showing that reversible Cy3-eIF1 binding is abolished when PICs lack (left) all eIF3 subunits or (right) just eIF3c. **c,** *F_rev_* for PICs containing eIF3, lacking all eIF3 subunits (-eIF3), and lacking the denoted eIF3 subunits. **d,** Percentage of trajectories where Cy3-eIF1 binding is detected at the time of mRNA loading (*F_bind,1_*). In **c** and **d**, error bars correspond to the standard deviation across independent replicates. *r* = 7 (+eIF3), *r* = 3 (-eIF3), *r* = 2 (-eIF3a), *r* = 3 (-eIF3b), *r* = 3 (-eIF3c), *r* = 3 (-eIF3i,3g).

By systematically omitting individual eIF3 subunits, we found that the eIF3c subunit is the primary component of eIF3 responsible for permitting reversible Cy3-eIF1 binding. Removing eIF3b or both eIF3i and eIF3g (eIF3i,3g) produced partial defects in Cy3-eIF1 binding, but dropping out eIF3a or eIF3c eliminated reversible binding and reduced the frequency with which initial Cy3-eIF1 binding was detectable (Figs. 2b-d). eIF3a is required for eIF3 to stably bind the PIC;^53^ therefore, it is unsurprising that reversible Cy3-eIF1 binding was undetected in experiments lacking eIF3a. In contrast, eIF3 complexes lacking eIF3c still bind the PIC with a dissociation constant (*K_d_*) of 65 ± 4 nM under our conditions, as shown by smFRET measurements tracking eIF3 binding to the PIC (see below). These results indicate that eIF3c is the primary subunit responsible for stabilizing Cy3-eIF1 on the PIC and permitting its reversible binding, but we cannot rule out a significant contribution from eIF3a.

It is unclear whether the PIC state promoted by eIF3 permits reversible Cy3-eIF1 binding allosterically via a conformational change in the 40S subunit or via a direct interaction between eIF3 and eIF1. eIF1 was reported to bind the NTD of eIF3c in the absence of 40S subunits with micromolar affinity^24^ and the pair may interact directly on the PIC.^12,13,24,33,34,54–56^ Interaction between eIF3c and eIF1 on the PIC has primarily been observed with human components, where the interacting segment of the eIF3c NTD is not conserved in *S. cerevisiae*.^33,34,54^ Therefore, eIF3 may stabilize eIF1 binding through distinct mechanisms in *S. cerevisiae* and human systems, and further work is needed to isolate the mechanisms by which eIF3 promotes eIF1 binding in each case.

### eIF5 binding to the PIC is gated by eIF1 dissociation and minimally affected by eIF3

Given that the eIF5 N-terminal domain (NTD) is reported to bind to a similar position on the PIC as eIF1 and stimulate start-codon commitment,^14,32,34^ we examined its impact on Cy3-eIF1 binding to the PIC. We observed that eIF5 suppresses reversible Cy3-eIF1 binding to the PIC in a manner that depends on GTP hydrolysis by eIF2•GTP. Reversible Cy3-eIF1 binding was only observed in ∼30% of PICs when eIF5 was equimolar with Cy3-eIF1, and this value dropped to <10% with saturating eIF5 (Figs. 3a,b). However, Cy3-eIF1 binding was still detected upon mRNA loading in ≥75% of trajectories and was only modestly destabilized with excess eIF5 (Fig. 3c), suggesting that eIF5 has little impact on eIF1 until it first dissociates from the PIC. When eIF2 was prepared with the slowly hydrolyzing GDPNP (eIF2•GDPNP), twice as many trajectories showed reversible Cy3-eIF1 binding than with eIF2•GTP in the presence of equimolar eIF5 (Fig. 3b). This observation, and that *k_on_* for Cy3-eIF1 decreased from 0.39±0.02 s^-1^ without eIF5 to 0.23±0.02 s^-1^ with equimolar eIF5 in the presence of eIF2•GDPNP (Supplementary Table 1), suggests that eIF1 and eIF5 compete for binding to the PIC prior to GTP hydrolysis by eIF2•GTP. GTP hydrolysis then triggers changes in the PIC that destabilize eIF1 binding and/or stabilize eIF5 binding, leading to the essentially irreversible loss of eIF1 from the PIC.

**Figure 3.**
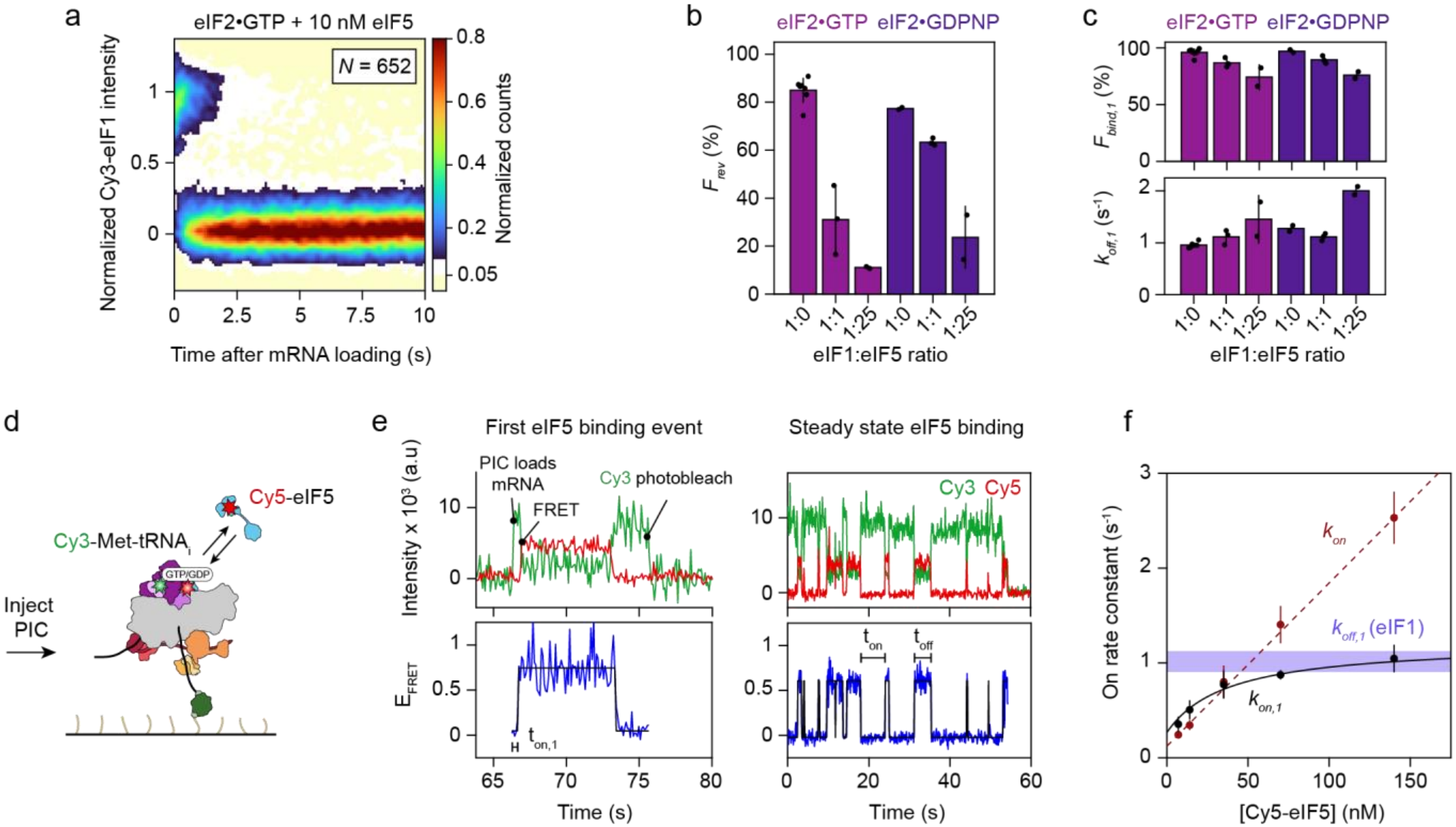
eIF5 outcompetes eIF1 for the PIC after start-codon recognition. **a**, Histogram generated from Cy3-eIF1 signals across *N* trajectories and synchronized to the time of mRNA loading for experiments with eIF2•GTP and 10 nM eIF5. Experiments are performed in the presence of eIF3 and with an mRNA containing an AUG start codon. **b,** *F_rev_* for PICs containing different eIF1:eIF5 molar ratios and with eIF2 pre-incubated with either GTP or GDPNP (eIF2•GTP/eIF2•GDPNP). Addition of eIF5 suppresses Cy3-eIF1 in a manner that depends on whether eIF2•GTP or eIF2•GDPNP is used. **c,** (top) *F_bind,1_* and (bottom) *k_off,1_* for the same conditions as in **b**, showing that the stability of the initially bound Cy3-eIF1 is weakly perturbed by eIF5. **d,** Schematic of the experiment used to monitor Cy5-eIF5 binding to the PIC upon mRNA loading and start-codon recognition. Binding is tracked as FRET between Cy3-Met-tRNA_i_ (labeled at U46) and Cy5-eIF5 (labeled in the NTD at residue 68). **e,** (Left) Representative Cy3 and Cy5 emission and FRET efficiency (E_FRET_) trajectories from an experiment where a PIC mixture containing 20 nM Cy3-Met-tRNA_i_ and 7 nM Cy5-eIF5 is stopped-flow injected into a flowcell containing surface-tethered mRNA with an AUG start codon. A time delay (*t_on,1_*) is always observed between mRNA loading (appearance of Cy3 intensity) and FRET between Cy3-Met-tRNA_i_ and Cy5-eIF5. (Right) Representative trajectory of steady-state binding and dissociation of eIF5 from the PIC after start-codon recognition. Data are described by a two-state HMM (black lines) **f,** Concentration dependence of rate constants for the first eIF5 binding event after mRNA loading (*k_on,1_*, black data points) and steady state eIF5 binding (*k_on_*, red-brown data points). Cy5-eIF5 concentrations were corrected for labeling efficiency. *k_on_* increases linearly with Cy5-eIF5 concentration (dashed line with slope: *k_a_* = 17 ± 2 μM^-1^ s^-1^), whereas *k_on,1_* approaches an offset similar to *k_off,1_* measured for Cy3-eIF1 (shaded purple region; width indicates standard deviation). *k_on,1_* data are described by a three-state sequential model plus an offset (solid line, eq. 2) with *k_a,1_* fixed to the steady state association rate of Cy5-eIF5 (17 μM^-1^ s^-1^) and *k_off,1_* fixed to the initial dissociation rate of eIF1 measured with Cy3-eIF1 (0.96 s^-1^). In **b**, **c**, and **f**, error bars correspond to the standard deviation across independent replicates. In **b** and **c**, *r* = 7 (GTP; 1:0), *r* = 3 (GTP; 1:1), *r* = 2 (GTP; 1:25), *r* = 2 (GDPNP; 1:0), *r* = 3 (GDPNP; 1:1), *r*= 2 (GDPNP; 1:25). In **f**, *r* = 3 for [Cy5-eIF5] = 7 nM and *r =* 2 for all other concentrations.

To assess how eIF5 outcompetes eIF1 after start-codon recognition, we tracked binding of eIF5 to the PIC using an smFRET signal between Cy3-Met-tRNA_i_ and Cy5-eIF5 (Figs. 3d-f). Upon stopped-flow injection of the PIC mixture into the flowcell, mRNA loading was detected by direct excitation of Cy3-iMet-tRNA_i_ prior to the onset of FRET with Cy5-eIF5 (E_FRET_ centered at ∼0.7; Fig. 3e & Extended Data Fig. 5a). This time delay between mRNA loading and FRET indicates that eIF5 does not stably bind the PIC until after start-codon recognition.

Increasing the concentration of eIF5 led to a plateau in *k_on,1_* near the value of *k_off,1_* measured for Cy3-eIF1. This trend is well described by a three-state sequential model in which eIF1 must first dissociate from the PIC with rate constant *k_off,1_* before eIF5 binds with rate constant *k_a,1_* (eqs. 1-2).

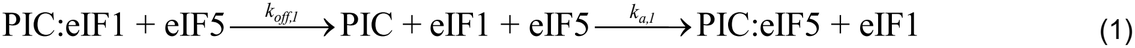

Where

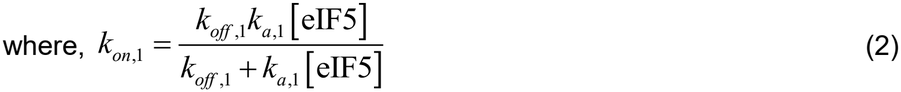

In Fig. 3f, *k_off,1_* was set to the initial dissociation rate measured for Cy3-eIF1 (0.96±0.05 s^-1^) and *k_a,1_* was set to the Cy5-eIF5 association rate determined from the linear concentration-dependence of *k_on_* measured under steady state conditions (17±2 μM^-1^ s^-1^). This behavior indicates that eIF5 does not stably bind the PIC until eIF1 has first dissociated after start-codon recognition. We questioned whether eIF5 could first bind the PIC in a conformation out of range for FRET with Cy3-iMet-tRNA_i_. Therefore, we measured *k_on,1_* by Cy3-eIF5 colocalization with the PIC, which is sensitive to eIF5 binding at any location on the PIC. Colocalization and smFRET measurements gave similar values of *k_on,1_* (Extended Data Figs. 5a,b), further supporting that eIF5 does not stably bind the PIC until after initial eIF1 dissociation. Furthermore, the lack of stable eIF5 binding prior to eIF1 dissociation suggests that GTP hydrolysis by eIF2•GTP does not occur until after start-codon recognition, consistent with the minimal GTP hydrolysis observed in our ensemble assays when using an mRNA that contains an AUC start codon or that lacks a start codon (Extended Data Figs. 2b,c). This interpretation is in contrast to previous models where eIF5 is proposed to induce GTP hydrolysis prior to start-codon recognition and P_i_ release is delayed until after eIF1 dissociation.^38^

Once bound to the PIC, eIF5 stability was sensitive to both GTP hydrolysis by eIF2•GTP and start-codon identity. Kinetic analysis of eIF5 binding stability indicated at least two dissociation rate components, *k_off,i_* = 1.3 ± 0.2 s^-1^ and *k_off,ii_* = 0.35 ± 0.04 s^-1^ (Figs. 4a,b). Similar results were obtained from Cy3-eIF5 colocalization data (Extended Data Figs. 5c-d), indicating that the eIF5 NTD is proximal to the P-site in all detected binding events. Measurements using eIF2•GDPNP instead of eIF2•GTP showed more uniform dissociation kinetics overall with a depletion of the *k_off,ii_* component (Extended Data Fig. 6). Importantly, our experiments cannot distinguish whether the differences observed between conditions with eIF2•GTP or eIF2•GDPNP stem from changes associated with GTP hydrolysis directly or instead from a delayed P_i_ release step. However, without evidence for a delay between these steps, we will state for simplicity that the observed differences result from GTP hydrolysis. Strikingly, eIF5 binding was destabilized ≥10-fold (*k_off,avg_* = 9 – 13 s^-1^) regardless of whether the AUG start codon was replaced with CUG, GUG, or no start codon (Figs. 4c,d), even though these codons exhibit highly variable levels of GTP hydrolysis by eIF2•GTP (Extended Data Figs. 2b,c). This finding, together with the observation that these rates are ∼10-fold faster than those observed with eIF2•GDPNP at an AUG start codon, indicates that stable eIF5 binding depends primarily on AUG recognition by the PIC with relatively minor sensitivity to GTP hydrolysis by eIF2•GTP.

**Figure 4.**
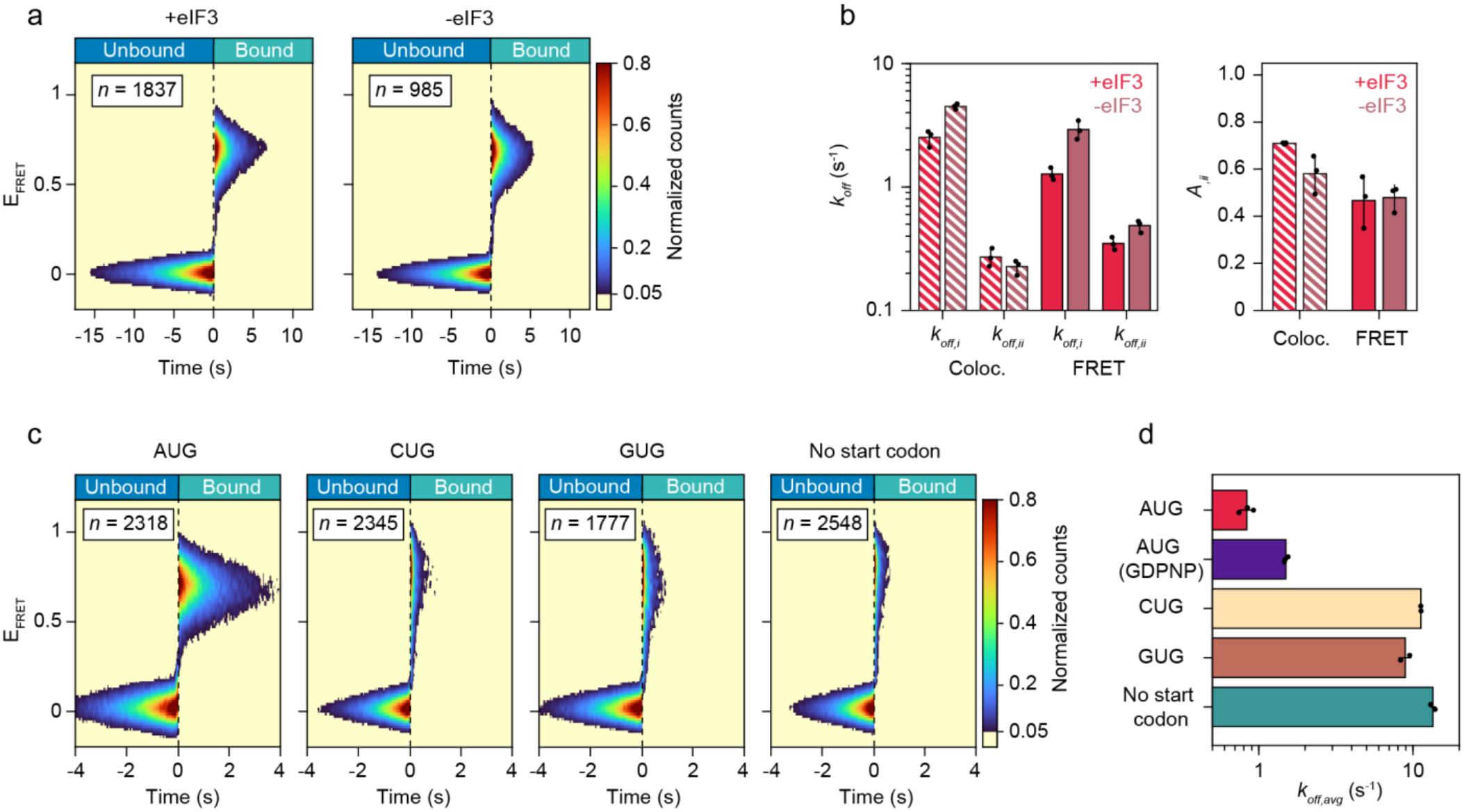
eIF5 binding stability strongly depends on start-codon identity with minimal sensitivity to eIF3. **a**, Histograms generated from *n* eIF5 binding events from steady-state smFRET trajectories as shown in Fig. 3e for PICs (left) with and (right) without eIF3. Data were synchronized such that the low and high E_FRET_ trajectory fragments are plotted along negative and positive time, respectively. Data were collected with a 100 ms exposure time. **b,** (left) Steady state eIF5 dissociation rate constants (*k_off,i_* and *k_off,ii_*) determined from smFRET and colocalization experiments with and without eIF3. Rate constants were extracted from bi-exponential fits to survival probability curves of the eIF5-bound state (Extended Data Fig. 5d). (Right) The normalized amplitude of the *k_off,ii_* component (*A_,ii_*) for each condition. Error bars correspond to the standard deviation across independent replicates. *r* = 3 for all conditions. **c,** Histograms generated from steady state smFRET trajectories acquired continuously with an exposure time of 25 ms using mRNAs with various start codons. eIF2•GTP and eIF3 are present in each experiment. **d,** Average dissociation rate constant, *k_off,avg_* (eq. 6), for different mRNAs showing that eIF5 binding is greatly destabilized at non-AUG codons. Rates for AUG conditions were determined from experiments with 100 ms exposure time, while those for non-AUG conditions used data with 25 ms exposure time. Error bars correspond to the standard deviation across independent replicates with *r* = 3 for AUG conditions and *r* = 2 for non-AUG conditions.

Reported interactions between eIF3 and eIF5 in the absence of the 40S subunit have led to proposals that eIF3 directly promotes eIF5 functions on the PIC;^13,24,58,59,62^ therefore, we questioned whether eIF3 contributes to AUG-specific stabilization of eIF5 binding. Removal of eIF3 had a negligible impact on *k_on,1_* in the presence of 10 nM eIF5 and only a minor effect on the steady state dissociation kinetics of eIF5 with eIF2•GDPNP and eIF2•GTP, with the most substantial change being a ∼2-fold increase in *k_off,i_* (Figs. 4a,b and Extended Data Figs. 5a,b and 6). These results indicate a minimal role for eIF3 in stabilizing eIF5 on the PIC. Therefore, the binding interactions between eIF3 and eIF5 off the PIC, evidenced by binding between the eIF3c NTD and eIF5 C-terminal domain *in vitro* and pull-down of eIF5 with eIF3 from cells,^12,13,24,58,62^ appear to be disrupted on the PIC or have little impact on eIF5 stability.

### Start-codon recognition and GTP hydrolysis destabilize eIF3 binding on the PIC

We have shown that eIF3 primarily affects PIC conformation and function at the early stages of start-codon selection involving eIF1, with a minimal role at later stages involving eIF5; however, it remains unclear whether the conformation and stability of eIF3 are also modulated in response to the functions of eIF1 and eIF5 as start-codon selection progresses. As shown in Fig. 5a, we developed an smFRET assay to probe eIF3 binding to the PIC via FRET between Cy3-40S subunits (labeled at the C-terminus of uS5) and Cy5-eIF3b (labeled at residue 460 in the WD40 domain). Under steady state conditions, we observed fluctuations between FRET states centered at E_FRET_∼0.5 and E_FRET_∼0 (Figs. 5b,c). The E_FRET_∼0.5 value is consistent with previous structural data showing eIF3b bound to the solvent side of the 40S subunit near the 3′ side of the mRNA.^32,34^ The concentration-dependent lifetime of the E_FRET_∼0 state suggests that transitions between these FRET states report on eIF3 binding to and dissociation from the PIC, rather than switching between eIF3-bound conformations (Fig. 5d). We questioned whether our smFRET signal reports on dissociation of the entire eIF3 complex from the PIC or just a subcomplex containing Cy5-eIF3b. Stopped-flow injection of a solution lacking all eIF3 subunits or lacking only eIF3a and eIF3c showed a single transition from E_FRET_∼0.5 to E_FRET_∼0 with identical rate constants (Extended Data Figs. 7a-f). These observations, together with the similarity of these rate constants to those obtained from steady state measurements, indicate that our smFRET signal reports on the dissociation of the full eIF3 complex from the PIC. Furthermore, eIF3 subcomplexes lacking eIF3c or eIF3i,3g dissociate ≥75-fold and ≥25-fold faster than the full complex, respectively (Extended Data Figs. 7g,h), indicating that contributions from eIF3 subcomplexes would be detected in our full-complex data if present. Therefore, we will refer to the E_FRET_∼0.5 and E_FRET_∼0 states as the bound and unbound states of eIF3, respectively, from here on.

**Figure 5.**
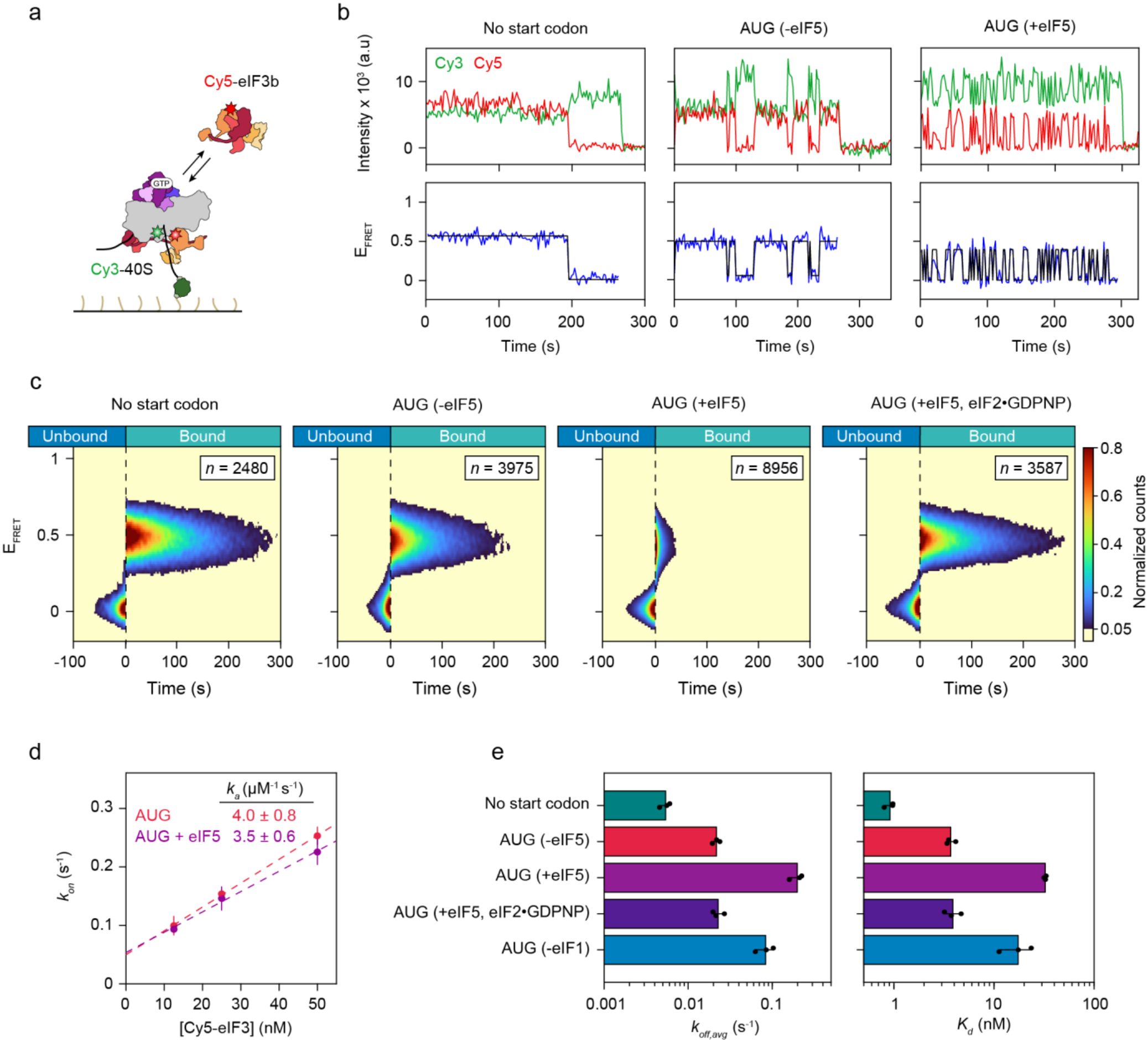
The PIC binding stability of eIF3 decreases in response to start-codon recognition and GTP hydrolysis by eIF2•GTP. **a**, Schematic of the smFRET assay used to monitor binding between eIF3 (Cy5-labeled at residue 460 of eIF3b) and the 40S subunit (Cy3-labeled at the C-terminus of uS5). **b,** Representative trajectories of steady-state fluctuations in Cy5-eIF3 PIC binding on an mRNA (left) lacking a start codon in the absence of eIF5, (center) with an AUG in the absence of eIF5, and (right) with an AUG in the presence of eIF5. **c,** Histograms from *n* Cy5-eIF3 binding events and synchronized as in Fig. 4a, showing that Cy5-eIF3 binding is destabilized upon AUG recognition and further destabilized after the addition of eIF5 with eIF2•GTP but not with eIF2•GDPNP. Data in **b** and **c** were collected with an exposure time of 400 ms and a shuttering interval of 2 s. **d,** Linear dependence of *k_on_* on the concentration of Cy5-eIF3 with and without eIF5, indicating that the loss of FRET corresponds to dissociation of eIF3 from the PIC. Association rate constants (*k_a_*) were determined from the slope of linear fits (dashed lines). **e,** Amplitude-weighted dissociation rate constant (*k_off,avg_*) and equilibrium constant (*K_d_*) determined from kinetic analysis of smFRET data across various conditions. Due to the wide range of off rates, *k_off,avg_* was calculated from measurements performed with time resolutions of 0.4, 2, and 5 s depending on the condition (see Methods for details). Data are plotted on a logarithmic scale. *k_off,avg_* is calculated as the amplitude-weighted sum of rate constants determined from bi-exponential fits to the survival probability curve of the bound state (eq. 6). *K_d_* is calculated as *k_off,avg_* divided by *k_a_*. Values of *k_off,avg_* and *K_d_* determined without a start codon, without eIF5, or with eIF2•GDPNP are upper bounds partially or fully limited by dye photobleaching (see text for details). In **d** and **e**, error bars correspond to the standard deviation across independent replicates. In **d,** *r* = 2, 3, and 2 for eIF3 concentrations of 12.5, 25, and 50 nM, respectively. In **e**, *r* = 3 for all conditions.

We found that eIF3 binding stability is highly sensitive to conformational changes in the PIC that occur during start-codon selection. At an AUG start codon and in the absence of eIF5, the survival probability of the eIF3-bound state is best described by a bi-exponential decay with rate constants *k_off,i_* = 0.04 ± 0.02 s^-1^ and *k_off,ii_* = ≤0.010 ± 0.001 s^-1^, where the sensitivity of *k_off,ii_* to laser power and shuttering suggests that it is an upper bound limited by the timescale of fluorophore photobleaching (Extended Data Figs. 8a-c). Both dissociation timescales appear within individual trajectories, suggesting that the binding stability of eIF3 is dictated by slow interconversions between PIC conformations. This bi-exponential behavior is also observed under pre-steady state dissociation conditions (Extended Data Fig. 8d). Only the *k_off,ii_* component is observed when the mRNA lacks a start codon (Extended Data Fig. 8c), indicating that the *k_off,i_* component is induced by conformational changes in the PIC upon start-codon recognition. Addition of eIF5 appears to bias the equilibrium toward the PIC conformation that destabilizes eIF3, leading to nearly 10-fold faster dissociation and reducing the amplitude of the slow phase to <0.1. Given these differences across conditions, we use the amplitude-weighted dissociation rate constant, *k_off,avg_* (eq. 6), to compare eIF3 binding stability unless noted otherwise.

eIF5 has no effect on eIF3 stability when eIF2 is prepared with GDPNP instead of GTP, indicating that destabilization of eIF3 binding is primarily driven by GTP hydrolysis by eIF2•GTP and the associated changes in the PIC rather than by a direct interaction with eIF5. This role of GTP hydrolysis is further supported by the observations that removing eIF5 after its incubation stabilized eIF3 only 2-fold and that full eIF5-induced destabilization of eIF3 still occurred with an eIF3c mutant lacking the reported binding domain for eIF5 (Extended Data Figs. 9a,b).^13^ We also found that eIF3 was destabilized 5-fold in a reversible manner when eIF1 was removed from solution in the absence of eIF5 (Fig. 5e & Extended Data Figs. 9c,d). This destabilization may stem from the loss of direct interactions between eIF1 and the eIF3c-NTD or from a conformational change in the PIC. Given that eIF3 was not destabilized when eIF1 PIC occupancy was reduced in the presence of eIF5 with eIF2•GDPNP (Fig. 5), removing eIF1 at an AUG codon most likely destabilizes eIF3 allosterically via a conformational change in the PIC. Regardless of the precise mechanism, this effect of eIF1 further highlights that the stability and likely conformation of eIF3 itself is highly sensitive to the status of other eIFs on the PIC.

Given that GTP hydrolysis by eIF2•GTP and the PIC-binding behaviors of eIF1 and eIF5 strongly depend on start-codon identity (Figs. 1, 4c,d & Extended Data Figs. 2b,c), we questioned how eIF3 binding stability varies at non-AUG start codons. Without a start codon, eIF3 stably bound the PIC, with a dissociation rate *k_off,avg_* ≤ 0.005 s^-1^ that is limited by fluorophore photobleaching. This rate was insensitive to the removal of eIF1 from or addition of eIF5 to solution (Extended Data Figs. 10a,b), consistent with our observations that, in the absence of a start codon, eIF1 does not reversibly bind the PIC and that eIF2•GTP undergoes minimal GTP hydrolysis. Intermediate behavior was observed with a CUG codon, where eIF5 induced bimodal behavior in which eIF3 was destabilized to AUG-like levels in a fraction of trajectories and unaffected in the others, leading to a bi-exponential decay of the survival probability for *k_off_* with fast-component amplitude of 40±4% (Extended Data Figs. 10c-e). This fast component is not observed with eIF2•GDPNP, suggesting that it reports on PICs that recognize the start codon and induce GTP hydrolysis of eIF2•GTP. Furthermore, the dependence of the fast-component amplitude on start-codon identity is highly correlated with the fraction of PICs that exhibit reversible eIF1 binding upon start-codon recognition (Fig. 1e and Extended Data Fig. 10f), suggesting a link between the PIC state that permits reversible eIF1 binding and subsequent eIF3 destabilization after GTP hydrolysis.

It remains unclear how the interactions between eIF3 and the PIC are reshaped upon start-codon recognition and GTP hydrolysis to destabilize eIF3 binding. Structural studies using yeast and mammalian systems proposed that the exchange of eIF1 for eIF5 and GTP hydrolysis by eIF2•GTP disrupt interactions between the eIF3c-NTD and eIF1 and, potentially, eIF2.^29,33,34^ Disruption of these interactions between eIF3c and the PIC may destabilize binding of the entire eIF3 complex. However, the stabilization offered by direct interaction with eIF1 appears minimal, as we still observed stable eIF3 PIC binding when reversible eIF1 binding was eliminated or reduced with mRNAs lacking a start codon or in the presence of eIF5 with eIF2•GDPNP, respectively (Fig. 5e & Extended Data Figs. 10a,b). The contributions of direct interactions between eIF2 and eIF3 remain unknown. In addition to changes in these specific interactions, start-codon recognition is accompanied by shifts in large-scale conformational equilibria in the PIC, with the most established change involving a transition from ‘open’, scanning-competent conformations toward ‘closed’, scanning-arrested conformations.^31,33,34^ Binding of eIF5, even in the presence of eIF2•GDPNP, is reported to bias the PIC toward closed conformations.^32,33,39^ Our observation that eIF3 binding stability was insensitive to the addition of eIF5 with eIF2•GDPNP suggests that eIF3 is destabilized by conformational changes that are distinct from the open-to-closed transition (Fig. 5e). As a result, the nature of the conformational changes that lead to eIF3 destabilization remain unclear, but they may be related to reported conformational transitions and alternative binding positions of the module containing eIF3b, eIF3i, eIF3g, and the C-terminal domain of eIF3a.^29,34^

## Discussion

We have systematically evaluated the binding kinetics and coupling between eIF1, eIF5, and eIF3 on the PIC from the initial recognition of the start codon until after GTP hydrolysis by eIF2•GTP, demonstrating that the PIC-binding kinetics of these factors are coupled through mechanisms that depend on the stage of start-codon selection (Fig. 6). Our work and others suggest that, at a minimum, eIF1 and eIF3 stably bind the scanning PIC prior to recognition of the start codon.^14,68^ Upon start-codon recognition, conformational changes in the PIC promote dissociation of eIF1 from the PIC on a ∼1 s timescale. eIF3 promotes a PIC conformation that stabilizes eIF1 binding and permits reversible binding of eIF1 to the PIC after start-codon recognition. It remains unclear whether eIF3 stabilizes eIF1 directly or allosterically via a conformational change in the 40S subunit. In turn, start-codon recognition reduces eIF3 binding stability on the PIC. Binding of eIF5 to the PIC and subsequent GTP hydrolysis by eIF2•GTP is gated by the initial dissociation of eIF1. eIF5 and eIF1 may briefly compete for binding on the PIC until GTP hydrolysis makes eIF1 dissociation essentially irreversible. eIF5 continues to reversibly bind the PIC until destabilized by binding of eIF5B and 60S subunit joining, as reported previously.^14,34^ Unlike eIF1, eIF3 has no measurable impact on eIF5 recruitment to the PIC and only a minor effect on eIF5 binding stability. In contrast, eIF5 indirectly destabilizes eIF3 binding by inducing GTP hydrolysis of eIF2•GTP and the associated conformational changes in the PIC. These results indicate that eIF3 binding is destabilized by compounding shifts in PIC conformation arising from both start-codon recognition and GTP hydrolysis by eIF2•GTP.

**Figure 6.**
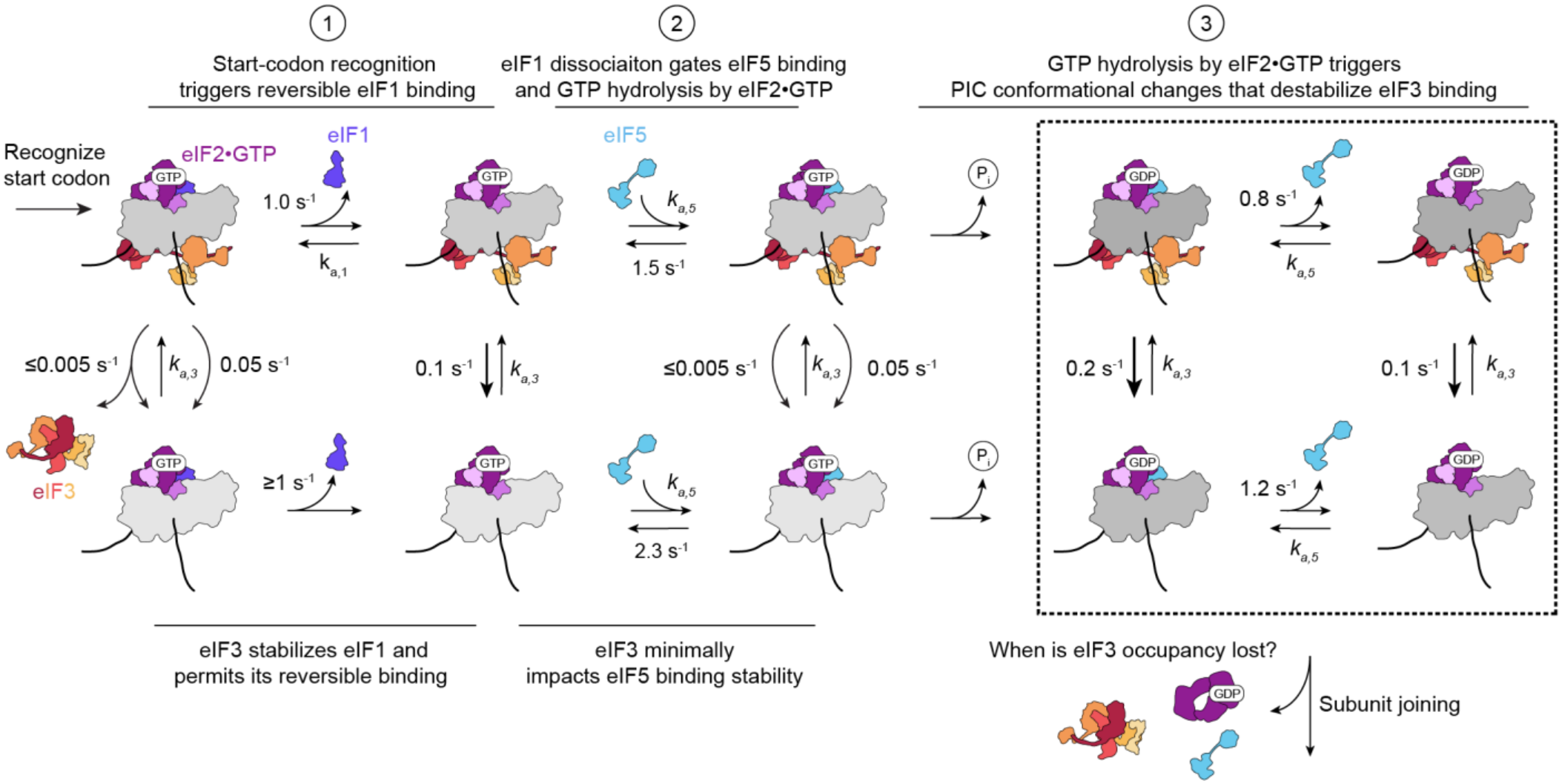
Overview of kinetic coupling between eIF1, eIF5, and eIF3 PIC binding during start-codon selection informed from our single-molecule fluorescence measurements. **1**, After the PIC loads and scans the mRNA with eIF1 and eIF3 stably bound, recognition of a start codon triggers dissociation of eIF1 and subsequent reversible binding to the PIC. eIF3 either promotes a PIC conformation (lighter shade a gray) or directly interacts with eIF1 to stabilize it on the PIC and permit its reversible binding. eIF3 binding is destabilized upon start-codon recognition in a manner that is likely linked to interconversion between PIC conformations that produce multiple eIF3 dissociation timescales. **2,** Initial eIF1 dissociation gates binding of eIF5 to the PIC, and the two factors compete for binding to the PIC until GTP hydrolysis by eIF2•GTP. eIF3 minimally impacts binding of eIF5 to the PIC. **3,** If proper start-codon recognition is achieved, GTP hydrolysis by eIF2•GTP triggers conformational changes in the PIC (darker shades of gray) that inhibit reversible binding of eIF1 and destabilize binding of eIF3. eIF5 continues to reversibly bind the PIC until downstream steps involving eIF5B and joining with the 60S subunit. eIF3 reversibly binds the PIC with *K_d_* = 33 ± 1 nM after GTP hydrolysis by eIF2•GTP, and it is unclear at what stage of translation initiation or elongation its reversible binding is lost. Dissociation rate constants for each transition are listed. No measurable differences were detected in association rates of eIF1 (*k_a,1_* = 42 ± 3 μM^-1^ s^-1^), eIF5 (*k_a,5_* = 17 ± 2 μM^-1^ s^-1^), and eIF3 (*k_a,3_* =4.0 ± 0.8 μM^-1^ s^-1^) across the measured conditions.

The differential impact of eIF3 on eIF1 compared to eIF5 likely underlies the enhanced stringency of AUG-codon selection conferred by the eIF3c subunit *in vivo*.^12,13^ Our data suggest that eIF3 primarily modulates the interplay between eIF1 and eIF5 by stabilizing eIF1 and permitting its reversible binding after start-codon recognition. In contrast, eIF3 minimally affects the stability of eIF5 on the PIC. eIF3 may also impact start-codon selection through interactions with eIF2 or through other interactions with the intersubunit face of the 40S subunit^29,34^, but the nature and function of these interactions require further investigation. We hypothesize that the PIC conformational change and/or reversible binding of eIF1 promoted by eIF3 should delay the eIF5-facilitated progression to later stages of start-codon selection, particularly at non-AUG codons where eIF5 PIC binding is destabilized (Figs. 4c,d). Although our experiments used uncapped mRNAs containing a single start codon, prolonged PIC binding by eIF1 is most important for the fidelity of translation initiation on full-length mRNAs containing poor-context or near-cognate start codons in the 5′ UTR.^20,22^ In these contexts, the impact eIF3 has on the PIC and eIF1 binding may lower the probability of pausing at poor start codons and enable the PIC to restart scanning toward the primary start codon.

The competition between PIC binding by eIF1 and eIF5, and their dependencies on start-codon identity, mirror recent reports in a reconstituted human system^14,37^, suggesting that the molecular pathways of start-codon selection are highly conserved across eukaryotes. eIF1 and eIF5 bind to and dissociate from the PIC on timescales of the same order of magnitude in each system, in agreement with structural studies that have revealed similar interactions of eIF1 and the eIF5-NTD with the PIC in yeast and humans.^32,34^ We also find that initial eIF5 binding to the PIC is gated by eIF1 dissociation at the start codon, consistent with the delay between start-codon recognition and eIF5 binding observed in the reconstituted human system.^14^ Although the effects of eIF3 on the interplay of eIF1 and eIF5 have not been characterized in mammalian systems, we speculate that the five eIF3 subunits in *S. cerevisiae* (a, b, c, i, g) contribute similarly to start-codon selection in mammals. In support of this idea, knockdown of eIF3c reduced start-codon selection stringency in human cells,^59,60^ eIF3 has been found to interact with eIF1 on the PIC and stabilize its binding,^33,34,54,56^ and mutation of the eIF5-binding domain in human eIF3c was recently shown to minimally affect eIF5 binding stability on the PIC.^59^ As in our *S. cerevisiae* system, it is unclear whether eIF3 promotes reversible eIF1 binding directly or allosterically in mammalian systems. The regions of the eIF3c NTD observed to interact with eIF1 in human systems are not conserved in *S. cerevisiae*,^34,54,69^ suggesting that the mechanism of eIF1 stabilization may differ. Furthermore, mammalian eIF3 contains seven additional subunits relative to *S. cerevisiae*, and multiple have been implicated in start-codon selection.^70^ Therefore, further investigation is required to establish which contributions from eIF3 to start-codon selection are and are not conserved in eukaryotes.

Our observation that eIF3 binding is severely destabilized during start-codon selection has implications for the roles of eIF3 during downstream steps of translation initiation and elongation.^47,52,61,71–75^ After GTP hydrolysis by eIF2•GTP, eIF3 binds the PIC with a *K_d_* of 33 ± 1 nM, which is still 10- to 100-fold lower than the estimated concentration of eIF3 in *S. cerevisiae* cells.^76,77^ Therefore, under physiological conditions, we expect eIF3 to occupy the PIC at this stage but be replaced every few seconds. Interestingly, the dissociation rate of eIF3 after GTP hydrolysis (0.20 ± 0.03 s^-1^) is similar to the rate of 60S subunit joining (0.3 s^-1^) measured under saturating ribosome conditions in a reconstituted *S. cerevisiae* system,^65^ suggesting that eIF3 may dissociate from the PIC and rebind before subunit joining. In earlier experiments with mammalian 48S complexes, the amount of eIF3 retained through sucrose-gradient centrifugation after eIF5 treatment depended on the mRNA substrate.^73^ The authors noted that much of the eIF3 loss on their shortest substrate likely occurred during centrifugation, leaving the kinetics of eIF3 exchange in solution unresolved. Furthermore, eIF3 is reported to remain bound to 80S ribosomes during early elongation in *S. cerevisiae* and human cells and is proposed to play a key role in reinitiation following uORF translation.^47,52,61,75,78^ The occupancy of eIF3 on the 80S ribosome was shown to decay with a half-life of ∼13 codons.^47,75^ Given an elongation speed of 4–9 codons per second,^79,80^ these data suggest that eIF3 is lost from the 80S on an average timescale of 1–3 s, similar to the average lifetime of 5 s measured for eIF3 after GTP hydrolysis by eIF2•GTP. However, interactions with specific mRNA elements may extend this eIF3 lifetime.^52,61^ One possibility is that the eIF3 destabilization induced by GTP hydrolysis sets the timescale for eIF3 dissociation during elongation and that the 80S ribosome inhibits eIF3 rebinding. Future work is needed to determine whether 80S formation destabilizes eIF3 binding, slows its reassociation, or both, to reduce eIF3 occupancy on elongating ribosomes.

## Methods

### Expression and purification of eIF1A, eIF2, eIF4G, eIF4E, eIF4A, and eIF4B

eIF1A was expressed with an N-terminal 6xHis tag followed by a tobacco etch virus (TEV) protease cleavage site in *E. coli* BL21(DE3) RIPL cells (Agilent) and purified as described previously.^81,82^ eIF2 containing a 6xHis tag on eIF2γ was expressed and purified from *S. cerevisiae* strain GP3511 as previously described.^81^

Full-length eIF4G containing a C-terminal TEV protease cleavage site, Fh8 tag, and 6xHis tag was co-expressed with full-length eIF4E in *E. coli* BL21(DE3) RIPL cells. The resulting eIF4G:E complex was purified as previously described.^83^ eIF4A containing an N-terminal 6xHis tag followed by a TEV protease cleavage site and eIF4B containing a C-terminal TEV protease cleavage site followed by a 6xHis tag were each expressed and purified from *E. coli* BL21(DE3) RIPL cells as described previously.^64,84^

### Expression, purification, and fluorophore labeling of eIF1

Two eIF1 mutants were generated for site-specific labeling by maleimide click chemistry. In the C64A/C89A/S2C mutant (eIF1^S2C^), each native cysteine was replaced with an alanine, and a fluorophore was conjugated at residue 2. For the C64A mutant (eIF1^C64A^), only one native cysteine was replaced with alanine, and the fluorophore was conjugated at residue 89. With the exception of data presented in Extended Data Fig. 3, we used the eIF1^S2C^ mutant throughout this work.

eIF1 was expressed with an N-terminal 6xHis tag followed by a TEV protease cleavage site in *E. coli* BL21(DE3) RIPL cells. Cells were grown at 37 °C to an absorbance at 600 nm (OD_600_) of 0.4-0.6. The temperature was lowered to 30 °C, and expression was induced by adding 0.5 mM isopropyl β-D-1 thiogalactopyranoside (IPTG, Goldbio). After 4 hours, the cells were pelleted, resuspended in eIF1 Lysis Buffer (20 mM HEPES•KOH pH 7.2, 500 mM potassium chloride (KCl), 20 mM imidazole, 10% v/v glycerol, 5 mM β-mercaptoethanol (βME)), flash-frozen as droplets in liquid nitrogen, lysed using a freezer mill, and stored at -80 °C for future use.

For purification, lysate powder was resuspended in ∼100 mL of eIF1 Lysis Buffer containing an EDTA-free protease inhibitor tablet (Roche), 10 mM magnesium chloride (MgCl_2_), 20 mM imidazole, and Turbo DNase (Invitrogen). The lysate was clarified by centrifugation at 31,500 rcf for 30 minutes and decanted. The lysate was loaded onto a 2 mL gravity column of nickel-nitrilotriacetic acid (Ni-NTA, Goldbio), washed with eIF1 Ni-NTA Wash Buffer (20 mM HEPES•KOH pH 7.2, 300 mM KCl, 20 mM imidazole, 10% glycerol), and eluted in the same buffer containing 250 mM imidazole. The solution was diluted to ∼150 mM KCl using K-100 buffer (20 mM HEPES•KOH pH 7.2, 100 mM KCl, 10% glycerol). The sample was then loaded onto a 5 mL HiTrap Heparin column (Cytiva), washed with K-100 buffer, and eluted in a linear 6 c.v. gradient from 0 – 100% K-1000 Buffer (20 mM HEPES•KOH pH 7.2, 1000 mM KCl, 10% glycerol). After adding 5 mM βME, the sample was incubated with 1/100 w/w TEV protease (as determined by Bradford assay) for 3–4 hours at room temperature. The sample was then flown over a Ni-NTA gravity column multiple times, and the flow-through was collected. Removal of any uncleaved 6xHis-tagged protein was confirmed by SDS-PAGE. The sample was then loaded onto a 5 mL HiTrap Heparin column, concentrated by step elution, and exchanged into Storage Buffer (20 mM HEPES•KOH pH 7.2, 100 mM potassium acetate (KOAc), 10% glycerol) with tris(2-carboxyethyl)phosphine (TCEP, Goldbio) added to a 20x molar excess of eIF1. Single-use aliquots were flash-frozen in liquid nitrogen and stored at -80 °C.

Fluorophore labeling was performed in a 500 μL reaction volume with 30 nmol eIF1, 600 nmol sulfo-Cy3- or sulfo-Cy5-maleimide (Lumiprobe), 2% v/v DMSO, and 300 nmol TCEP. The labeling reaction was incubated at 4 °C for ∼12 hours. After quenching the reaction with DTT, free dye-maleimide was separated from the Cy3/Cy5-eIF1 on a Superdex 75 Increase column (Cytiva). The labeling efficiency was ∼100%, as determined by comparing the absorbance at 280 nm with the absorbance maximum of the fluorophore in the visible region.

### Expression, purification, and labeling of eIF5

Wild-type eIF5 and mutants for fluorophore labeling were expressed and purified as previously reported,^11,81^ with some modifications. For site-specific labeling of eIF5, we used a construct in which the three exposed native cysteines were mutated to serine (C6S, C289S, C294S), and the residues that make up the zinc-binding domain were retained (C99, C102, C121, C124). A cysteine residue was introduced at position 68 (eIF5^S68C^) in the N-terminal domain to enable site-specific labeling via maleimide-based click chemistry.

eIF5 was expressed using the pTYB2 vector in *E. coli* BL21(DE3) RIPL cells, which generates eIF5 with C-terminally fused intein and chitin-binding proteins. Cells were grown at 37 °C to OD_600_ of 0.4-0.6. The temperature was lowered to 16 °C, and after waiting for 1 hour, expression was induced overnight by adding 0.5 mM IPTG. The cells were pelleted, resuspended in eIF5 Lysis Buffer (20 mM HEPES•KOH pH 7.2, 500 mM KCl, and 10% v/v glycerol), flash-frozen as droplets in liquid nitrogen, lysed using a freezer mill, and stored at -80 °C for future use.

For purification, lysate powder was resuspended in eIF5 Lysis Buffer lacking glycerol and containing an EDTA-free protease inhibitor tablet, 10 mM MgCl_2_, and Turbo DNase. The lysate was clarified by centrifugation at 31,500 rcf for 30 minutes and decanted. After adding 0.1% v/v TritonX-100 and 1 mM EDTA, the lysate was added to 5 mL of chitin resin (New England Biolabs) equilibrated with eIF5 Lysis Buffer in a gravity column. The lysate was incubated with the chitin resin by rocking at 4 °C for 1 hour and drained from the gravity column. The chitin resin was then washed with 60 mL Intein Wash Buffer (20 mM HEPES•KOH pH 7.2, 1 M KCl, 0.1% v/v TritonX-100, and 1 mM EDTA). The resin was then washed with 50 mL of Intein Cleavage Buffer (pH 8.0, 20 mM HEPES•KOH, 500 mM KCl, 1 mM EDTA), and the column was drained until the buffer level was just above the resin. For WT eIF5, 10 mL of Intein Cleavage Buffer containing 75 mM DTT was added, and 5 mL of buffer was drained from the column. If labeling eIF5, 100 mM hydroxylamine•HCl (Thermo Scientific) was added to the Intein Cleavage Buffer to ensure removal of the C-terminal thiol on eIF5 after intein cleavage, and the buffer was readjusted to pH 8.0. The resin was incubated overnight at room temperature.

The Intein Cleavage Buffer was drained from the column until no protein was detected via Bradford Assay. Then, the solution was diluted to ∼100 mM KCl using Dilution Buffer (20 mM HEPES•KOH and 10% v/v glycerol). This sample was loaded onto a 5 mL HiTrap Heparin column, washed with K-100 Buffer, and eluted in a 6 C.V. linear gradient from 0 – 100% K-1000 Buffer. The solution was again diluted to ∼100 mM KCl using Dilution Buffer, loaded onto a 5 mL HiTrapQ column (Cytiva), step-eluted at ∼640 mM KCl, and diluted to ∼400 mM KCl. WT eIF5 was dialyzed into eIF5 Storage Buffer (20 mM HEPES pH 7.4, 100 mM KOAc, 10% v/v glycerol, and a 10x molar excess of TCEP relative to the protein concentration) overnight, and single-use aliquots were flash-frozen and stored at -80 °C.

Fluorophore labeling of eIF5^S68C^ was performed in a 500 μL reaction volume with 30 nmol eIF5, 300 nmol sulfo-Cy3- or sulfo-Cy5-maleimide, 2% v/v DMSO, and 300 nmol TCEP. Reactions were carried out for 3 hours at room temperature. Fluorophore-labeled eIF5 was separated from free dye and exchanged into Storage Buffer on a Superdex 200 Increase column (Cytiva). Single-use aliquots were then flash-frozen and stored at -80 °C. This reaction condition yielded a labeling efficiency of 71%, as determined by UV/Vis absorption. The construct containing only the C6S, C289S, and C294S mutations showed 2% labeling, indicating that eIF5^S68C^ is predominantly labeled at residue 68 and not at the C-terminus.

### Expression, purification, and labeling of eIF3

Expression and purification of WT recombinant eIF3a, eIF3b, eIF3c, and eIF3i,3g were performed as described previously.^57^ eIF3c^61-end^ and eIF3b^S460C^ were expressed and purified using the same protocols as for the WT subunits. Cy5 labeling of eIF3b^S460C^ was performed in a 500 μL reaction volume in K-200 buffer (20 mM HEPES•KOH pH 7.2, 200 mM KCl, 10% glycerol) with 20 nmol eIF3b^S460C^, 200 nmol sulfo-Cy5-maleimide, 2% v/v DMSO, and 200 nmol TCEP. Labeling reactions were carried out for 2 hours at room temperature. Fluorophore-labeled eIF3b was separated from free dye on a Superdex 200 Increase column. Single-use aliquots were then flash-frozen and stored at -80 °C. The labeling efficiencies of eIF3b^S460C^ and WT eIF3b were 107% and 6%, respectively, as determined by UV/Vis absorption, suggesting that eIF3b^S460C^ is predominantly single-labeled at residue 460, with a minor population of molecules labeled at both residue 460 and one or more of the six native cysteine residues.

### Cloning, purification, and labeling of 40S subunits

To site-specifically label 40S subunits, a flexible linker and S6 tag (GGGGGSGDSLSWLLRLLN)^85^ were appended to the C-terminus of ribosomal protein uS5 using CRISPR-Cas9 gene editing. Plasmid RG638,^86^ expressing Cas9 and the respective guide RNA, and a repair template containing the S6 tag were transformed into the W303 *S. cerevisiae* strain, LSY679. Colonies containing the plasmid were selected for on G418-containing YPD plates, screened by PCR, and sequenced to confirm proper incorporation of the S6 tag.

Wild-type and S6-tagged 40S subunits were purified according to established protocols with minor modifications. Cells were grown while shaking at 30°C to an OD_600_ of 0.8-1.0 prior to being pelleted, resuspended in Ribosome Lysis Buffer (20 mM HEPES•KOH pH 7.2, 100 mM KOAc, 5 mM magnesium acetate (Mg(OAc)_2_), and 5 mM βME), flash-frozen as droplets in liquid nitrogen, lysed using a freezer mill, and stored at -80 °C.

Lysate powder was resuspended in ∼100 mL Ribosome lysis buffer supplemented with an EDTA-free protease inhibitor, Turbo DNAse, and 1 mg/mL heparin (Sigma-Aldrich). The lysate was clarified by centrifugation at 31,500 rcf for 30 minutes, decanted, and split across several centrifuge tubes. In each tube, ∼3 mL of High-Salt Sucrose Cushion Buffer (20 mM HEPES•KOH pH 7.2, 100 mM KOAc, 500 mM KCl, 2.5 mM Mg(OAc)_2_, 34% w/v sucrose, and 5 mM βME) was added underneath ∼22 mL of lysate. 80S ribosomes were pelleted through the High-Salt Sucrose Cushion Buffer by ultracentrifugation at 60,000 rpm in a T_i_ 70 rotor (Beckman Coulter) for 2 hours at 4 °C. Each pellet was washed with 1 mL of Subunit Separation Buffer (50 mM HEPES•KOH pH 7.2, 550 mM KCl, 2 mM MgCl_2_, and 5 mM βME) and dried for ∼10 minutes at room temperature. The pellets were resuspended in ∼0.4 mL of Subunit Separation Buffer while nutating on ice for 1-2 hours. After resuspension, the 80S solutions were pooled and diluted to ∼3 μM in Subunit Separation Buffer. Puromycin dihydrochloride (Goldbio) was added to a concentration of 2 mM to facilitate dissociation of the 40S subunits from the 60S subunits. The reaction was carried out on ice for 10 minutes, followed by 15 minutes at 37 °C. Then, ∼1 mL of reaction was layered on top of a 10-35% sucrose density gradient prepared in Subunit Separation Buffer with 3 mM MgCl_2_ and 0.1 mM EDTA. The 40S and 60S subunits were separated by ultracentrifugation at 22,000 rpm in a SW32 T_i_ rotor (Beckman Coulter) for 17 hours at 4 °C. Sucrose density gradients were fractionated using a BioComp Instruments Piston Gradient Fractionator. Fractions containing 40S subunits were pelleted through High-Salt Sucrose Cushion Buffer as performed above.

For S6-tagged 40S subunits, pellets were washed with and resuspended in Ribosome Labeling Buffer (50 mM HEPES•KOH pH 7.2, 10 mM MgCl_2_, and 2 mM DTT). In preparation for labeling reactions, 660 uM of coenzyme A (CoA, Fisher Scientific) dissolved in Ribosome Labeling Buffer was reacted with 880 uM of sulfo-Cy3-maleimide for 2 hours at room temperature. The mixture was then incubated with 8 mM DTT for 20 minutes to quench the remaining sulfo-Cy3-maleimide. For labeling reactions, 2 μM S6-tagged 40S subunits were incubated with 4 μM Sfp synthase and 40 μM coA-Cy3 at 30 °C for 45 minutes. The labeling reaction was then layered on top of a 10-35% sucrose density gradient and ran as described above. The following day, gradients were fractionated, and Cy3-40S subunits were pelleted through Storage Buffer Cushion Buffer (20 mM HEPES•KOH pH 7.2, 100 mM KOAc, 2.5 mM Mg(OAc)_2_, 30% w/v sucrose, and 5 mM βME) as described for the High-Salt Sucrose Cushion above. The pellets were washed and resuspended in Ribosome Storage Buffer (20 mM HEPES•KOH pH 7.2, 100 mM KOAc, 2.5 mM Mg(OAc)_2_, 8.5% w/v sucrose, and 25 μM TCEP). Single-use aliquots were flash-frozen and stored at -80 °C. The fluorophore-labeling efficiency was estimated to be ∼100% based on a Cy3-protein standard curve measured with SDS-PAGE.

WT 40S subunits were prepared the same as for S6-tagged 40S subunits, except that pellets were washed with and resuspended in Subunit Separation Buffer after the second High-Salt Sucrose Cushion Buffer and no labeling reaction was performed.

### Purification and labeling of Met-tRNA_i_

Unlabeled *S. cerevisiae* Met-tRNA_i_ was generated by *in vitro* transcription, purified, and charged with methionine as described previously.^57^ To fluorophore-label Met-tRNA_i_, solid-phase-synthesized tRNA_i_ was purchased from TriLink with an amino C6 linker at the C5 position of U46. Fluorophore-labeling reactions were performed in 200 μL of 200 mM Sodium Phosphate Buffer (pH 8.5) with 5 nmol tRNA_i_, 1 μmol sulfo-Cy3-NHS ester, and 10% v/v DMSO. Reactions were incubated at room temperature for 45 min. Reactions were quenched by adding 300 mM NaOAc pH 5.2, and solutions were run through three PD SpinTrap G-25 columns (Cytiva) to separate free dye from the tRNA_i_. The solution was mixed with 3 volumes of cold ethanol and incubated at -20 °C overnight to precipitate. The precipitate was pelleted at 21,000 rcf with a benchtop centrifuge, washed with 70% ethanol/water, and pelleted again. The pellet was then resuspended and charged with methionine as reported for unlabeled tRNA_i_.^57^ The fluorophore-labeling efficiency was ∼50% based on UV/Vis absorption.

### mRNA sequences and labeling for single-molecule microscopy

Uncapped, model mRNAs used for single-molecule fluorescence measurements were purchased from Integrated DNA Technologies at RNase-free, HPLC-purified grade. All mRNAs contained a 3′ biotin with a triethylene glycol spacer (Biotin-TEG). For fluorophore labeling, mRNAs contained a thymine nucleotide with an amino C6 modification at the C5 position (iAmMC6T). All mRNAs used for single-molecule fluorescence measurements were 60 nts in length. Start codons were located at position 24, and iAmMC6T modifications were at position 43. Each mRNA sequence is listed below.

AUG:

5′-GGCAACAACAACAACAACAA**CAAAUGG**AACAACAACAACAAC(iAmMC6T)ACAACAACAACAGUCGA(3BioTEG)-3′

No start codon:

5′-GGCAACAACAACAACAACAA**CAACAAC**AACAACAACAACAAC(iAmMC6T)ACAACAACAACAGUCGA(3BioTEG)-3′

AUC:

5′-GGCAACAACAACAACAACCA**AAAAUCG**AACAACAACAACAAC(iAmMC6T)ACAACAACAACAGUCGA(3BioTEG)-3′

CUG:

5′-GGCAACAACAACAACAACCA**AAACUGG**AACAACAACAACAAC(iAmMC6T)ACAACAACAACAGUCGA(3BioTEG)-3′

UUG:

5′-GGCAACAACAACAACAACCA**AAAUUGG**AACAACAACAACAAC(iAmMC6T)ACAACAACAACAGUCGA(3BioTEG)-3′

GUG:

5′-GGCAACAACAACAACAACCA**AAAGUGG**AACAACAACAACAAC(iAmMC6T)ACAACAACAACAGUCGA(3BioTEG)-3′

Labeling reactions were performed in 200 μL of 200 mM Sodium Phosphate Buffer (pH 8.5) with 1 nmol mRNA, 500 nmol sulfo-Cy5-NHS ester, and 10% v/v DMSO. Reactions were incubated at room temperature for 45 min. Reactions were quenched by adding 300 mM NaOAc pH 5.2, and solutions were run through three PD SpinTrap G-25 columns (Cytiva) to separate free dye from the mRNA. The solution was mixed with 3 volumes of cold ethanol and incubated at -20 °C overnight to precipitate. The precipitate was pelleted at 21,000 rcf with a benchtop centrifuge, washed with 70% ethanol/water, and pelleted again. The pellet was resuspended in water, bound and washed on a Monarch Spin RNA Cleanup Column (New England Biolabs), and eluted in water. The fluorophore-labeling efficiency was ∼100% based on UV/Vis absorption.

### Standard reaction buffer

Biochemical assays and single-molecule fluorescence experiments were performed in Reaction Buffer (20 mM HEPES•KOH pH 7.2, 100 mM KOAc, and 3 mM Mg(OAc)_2_) that has been previously used for *in vitro* studies of *S. cerevisiae* translation initiation.^46,64,81,83^

### Biochemical assays

Recruitment of [^32^P]-cap-labeled *rpl41a* mRNA was performed and analyzed as previously described (Extended Data Figs. 1b-d),^46,57,64^ with minor modifications. Ternary complex (TC) was prepared at a 10x concentration by incubating 3 μM eIF2 with 4 mM GDPNP•Mg^2+^ in Reaction Buffer for 10 min, then adding 3.5 μM Met-tRNA_i_ and incubating for another 5 min. Unless noted otherwise, reactions were performed with final concentrations of 1 μM eIF1, 1 μM eIF1A, 300 nM eIF2•GDPNP, 350 nM Met-tRNA_i_, 2 μM eIF4A, 400 nM eIF4B, 50 nM eIF4G, 50 nM eIF4E, 50 nM 40S subunit, and 2 mM ATP•Mg^2+^ in Reaction Buffer. mRNA recruitment was initiated by adding [^32^P]-cap-labeled *rpl41a* to 15 nM, and reactions were incubated at 26 °C. For time-course experiments, 5 μL of reaction solution was removed, mixed with 1 μL of Native Loading Buffer (0.05% bromophenol blue and 50% sucrose in Reaction Buffer), and loaded onto an actively running 4% polyacrylamide (37.5:1 acrylamide:bis-acrylamide) gel made with THEM Buffer (34 mM Tris Base, 57 mM HEPES, 0.1 mM EDTA, 2.5 mM MgCl_2_) at specified time points. For endpoint experiments, all lanes were loaded on an actively running gel at the same time. Gels were run for 75 min at 200 V. The gel cassette was maintained at a 16 °C set point with a circulating water chiller. Gels were then dried under vacuum and at 80 °C for ∼30 min on filter paper and exposed to a phosphor screen overnight. The phosphor screen was imaged on an Amersham Typhoon 5 Biomolecular Imager. TIFF images were analyzed using custom-written MATLAB scripts. A constant background subtraction was applied to each lane using a region near the edge of the image. Within each lane, the intensity of each band was calculated as its integrated intensity minus a local background. The fraction of recruited mRNA was calculated by dividing the intensity of the PIC band by the sum of the intensity of all other bands.

eIF3-PIC binding assays (Extended Data Fig. 1e) were performed identically as previously described.^46,57^ A model mRNA labeled with fluorescein was used for each experiment: 5′-GGCAACAACAACAACAACAACAAAUGGAACAACAACAACAACAAAGUCGA-fluorescein-3′

TIFF images were analyzed using ImageJ.^87^ The fraction of PICs containing eIF3 was calculated as the integrated intensity of the eIF3-bound band over the sum of the eIF3-bound and eIF3-unbound bands.

Assays monitoring GTP hydrolysis from eIF2•GTP (Extended Data Fig. 2) were performed using [α-^32^P]-GTP, similar to previous reports.^11^ A 4x TC mix was prepared by incubating 3 μM eIF2 with 2 nM [α-^32^P]-GTP in Reaction Buffer on ice for 15 min before adding 3 μM Met-tRNA_i_. TC was added to a 2x PIC solution containing 2 μM eIF1, 2 μM eIF1A, 200 nM 40S subunit, and 400 nM eIF3 in Reaction Buffer. The reaction was initiated by adding eIF5 and mRNA. The mRNA was identical to that used for eIF3-PIC binding assays but without fluorescein. Final concentrations were 750 nM eIF2, 500 pM [α-^32^P]-GTP, 750 nM Met-tRNA_i_, 1 μM eIF1, 1 μM eIF1A, 100 nM 40S subunit, 200 nM eIF3, 2 μM mRNA, and 50 nM eIF5. At each specified time point, 3 μL was removed from the reaction and quenched with 1 μL of 500 mM EDTA pH 8.0. At the end of the reaction, 1.5 μL of each quenched time-point solution was spotted onto a polyethyleneimine (PEI) Cellulose F thin-layer chromatography (TLC) plate (Sigma-Aldrich). Once the spots dried, [α-^32^P]-GTP and [α-^32^P]-GDP were separated by TLC using 0.4 M Potassium phosphate buffer pH 3.4 as the mobile phase. After drying, the plates were exposed to a phosphor screen overnight and imaged the following day on an Amersham Typhoon 5 Biomolecular Imager. TIFF images were analyzed using ImageJ. The fraction of GTP hydrolyzed was calculated as the integrated intensity of the GDP spot divided by the sum of the integrated intensities of the GTP and GDP bands.

### Single-molecule fluorescence microscopy

All single-molecule fluorescence experiments were performed with a home-built, prism-based total internal reflection fluorescence (TIRF) microscope. Unless specified otherwise, samples were excited with the 532 nm output of a diode-pumped solid-state laser (gem532, Laser Quantum). The estimated laser power density at the sample ranged from 0.8 to 8 W cm^-2^, depending on the exposure time. Exposure times ranged from 25 ms to 400 ms depending on the specific experiment, and mechanical shuttering of the excitation beam was used as specified to further reduce the effective frame rate. Cy3 and Cy5 emission were imaged on separate halves of an Andor Ultra 888 electron-multiplying charge-coupled device (EMCCD) camera with 2×2-pixel binning. Data acquisition was controlled using Micro-Manager software.^88^ Imaging conditions used for each experiment are provided in Supplementary Table 1.

Experiments were performed in flowcells (volume of ∼7 μL) assembled from a quartz microscope slide and borosilicate coverslip and separated by strips of double-sided tape. The flowcell-facing sides of the slide and coverslip were passivated as previously described^89^, with a few minor modifications. We treated the slides and coverslips in a single passivation step using a mixture of methoxy-terminated PEG silane (4.5% w/v, 2,000 kDa, Laysan Bio) and biotin-terminated PEG silane (0.0005% w/v, 2,500 Da, Laysan Bio) in 1% v/v acetic acid and 1 M MgSO_4_. The cloud-point solution was vortexed, centrifuged to separate layers, and the bottom layer, which is rich in MgSO_4_ and depleted of PEG,^90^ was pipetted directly onto each slide and sandwiched with a coverslip for passivation. The reaction was allowed to proceed for 22 hours at room temperature in a humidified chamber in the dark.

Prior to each experiment, flowcell chambers were prepared by washing with Reaction Buffer and then incubating with 0.1% v/v Tween-20 (Fisher Scientific) in Reaction Buffer for 2 min. This solution was washed out with Reaction Buffer, and the flowcell was incubated with 10 nM streptavidin in Reaction Buffer for 1 min. After washing the flowcell with Reaction Buffer, a solution of 50 pM 3′-biotynlated mRNA in Reaction Buffer lacking Mg(OAc)_2_ was incubated in the flowcell for 45 s before being washed out with Reaction Buffer. All experiments were performed in Imaging Buffer, which was composed of Reaction Buffer supplemented with 1% w/v glucose (Sigma-Aldrich), 20 μg/mL glucose oxidase (Sigma-Aldrich), 17 μg/mL catalase (Sigma-Aldrich), 1 mM cyclooctatetraene (Sigma-Aldrich), 1 mM nitrobenzoic acid (Sigma-Aldrich), and 2 mM Trolox (Tokyo Chemical Industry) aged to 2% oxidation by UV exposure. Glucose oxidase and catalase were purified of contaminating RNases prior to use. Specific PIC binding to the surface-tethered mRNA, rather than non-specific binding of the PIC to the microscope slide, was confirmed by detecting the loss of fluorescent molecules after injection of 100 mM EDTA or 0.1 mg/mL RNase A in Imaging Buffer. Furthermore, FRET was not observed for any of the reported signals in the absence of tethered mRNA.

### Single-molecule fluorescence measurements of eIF1 binding

With the exception of data presented in Extended Data Fig. 3, PIC binding characteristics of eIF1 were measured by colocalization of Cy3-eIF1 with a FRET signal between Cy3-40S and Cy5-mRNA. Prior to injection into the flowcell, PIC mixtures were incubated at room temperature for 15 min. eIF3 and TC containing eIF2•GTP or eIF2•GDPNP were prepared identically as described above for mRNA recruitment gel-shift assays. During an experiment, surface-tethered Cy5-mRNA was directly excited (OBIS 640 LX, Coherent) for 10 frames, the 640 nm excitation was shuttered off, and 532 nm excitation was shuttered on prior to injection of PIC mixtures. Unless specified otherwise, PIC mixture containing 10 nM Cy3-40S subunit, 10 nM Cy3-eIF1, 1 μM eIF1A, 300 nM TC, and 200 nM eIF3 in Imaging Buffer was stopped-flow injected into the flowcell. When included, eIF5 was added to the PIC mixture 5 min before injection. Movies were acquired continuously at an exposure time of 100 ms for 4000–5000 frames. For conditions with full eIF3, mRNA loading (i.e., Cy3-40S-to-Cy5-mRNA FRET) was detected in approximately 300–500 pixels per injection movie. For conditions lacking eIF3 subunits, 50 – 100 mRNA loading events were detected per movie, and 2-3 injection experiments were pooled for each reported replicate.

The observable time window (1/*k_win_*) for steady state Cy3-eIF1 binding to and dissociation from the PIC (1/*k_win_*) was truncated by a photochemical process mediated by Cy3 excitation. The value of *k_win_* was sensitive to the concentrations of Cy3-eIF1 and unlabeled eIF1, the excitation laser power, and the fluorophore identity (Extended Data Figs. 4a-d). Furthermore, after waiting 10 minutes and moving to a new field of view, reversible Cy3-eIF1 binding was observed by nearly all PICs (Extended Data Figs. 4e-g). These observations suggest that photoexcitation of Cy3-eIF1 on the PIC induces a photochemical process that either stabilizes its binding to the PIC or prevents subsequent Cy3-eIF1 molecules from binding.

smFRET measurements of eIF1 binding were performed identically to the colocalization measurements, except that the 10x TC mix was prepared with 400 nM Cy3-Met-tRNA_i_ (∼50% labeling efficiency) and Cy5-eIF1 (labeled at residue 89) was used. The PIC mixture injected into the flowcell contained 50 nM 40S subunit, 10 nM Cy5-eIF1, 1 μm eIF1A, 300 nM eIF2•GTP, 40 nM Cy3-Met-tRNA_i_, and 200 nM eIF3 in Imaging Buffer.

### Single-molecule fluorescence measurements of eIF5 binding

smFRET measurements of eIF5 binding were performed using Cy5-eIF5 and Cy3-Met-tRNA_i_. 10x TC mix was prepared identically to that used for smFRET measurements with Cy5-eIF1. Unless specified otherwise, PIC mixture containing 50 nM 40S subunit, 50 nM eIF1, 1 μM eIF1A, 300 nM eIF2•GTP, 40 nM Cy3-Met-tRNA_i_, 200 nM eIF3, and 7 nM Cy5-eIF5 in Imaging Buffer was stopped-flow injected into the flowcell containing surface-tethered, unlabeled mRNA. Injection-experiment movies were acquired continuously at an exposure time of 60 ms. For steady-state measurements, the injected PIC solution was incubated in the flowcell for 5–15 min before being replaced with a solution that, unless specified otherwise, contained 50 nM eIF1, 1 μM eIF1A, 300 nM eIF2•GTP, 200 nM eIF3, and 7 nM Cy5-eIF5. Steady state movies were acquired continuously at an exposure time of 100 ms, except for the data in Figs. 4c,d, where 25 ms was used. Experiments lacking eIF3 did not include eIF3 in either the initial injection or subsequent wash solutions.

We monitored colocalization of Cy3-eIF5 with FRET between Cy3-40S and Cy5-mRNA under continuous illumination, as in the smFRET experiments. Unless specified otherwise, PIC solution containing 7 nM Cy3-40S subunit, 50 nM eIF1, 1 μM eIF1A, 300 nM eIF2•GTP, 300 nM Met-tRNA_i_, 200 nM eIF3, and 10 nM Cy3-eIF5 in Imaging Buffer was stopped-flow injected into the flowcell containing surface-tethered Cy5-mRNA. Prior to steady-state measurements, the injected PIC solution was incubated in the flowcell for 5–15 min, then replaced with a solution containing all components except Cy3-40S subunits.

### smFRET measurements of eIF3 binding

eIF3 binding experiments were performed using an smFRET signal between Cy5-eIF3b and Cy3-40S. Cy5-eIF3 complexes were assembled with molar ratios of 1.5:1:1.5:1.5:1.5 for eIF3a:Cy5-eIF3b:eIF3c:eIF3i:eIF3g to minimize formation of partial eIF3 complexes containing Cy5-eIF3b. Unless specified otherwise, PIC solution was prepared in Imaging Buffer with 10 nM Cy3-40S, 1 μM eIF1, 1 μM eIF1A, 300 nM eIF2•GTP, 300 nM Met-tRNA_i_, 25 nM Cy5-eIF3. For steady state measurements, PIC solutions were incubated in the flowcell for 5 – 10 min and then replaced with a solution containing all components except Cy3-40S subunits. Measurements were collected with an exposure time of 400 ms under continuous illumination or with shuttering at 2- or 5-s intervals. To measure dissociation of Cy5-eIF3 under pre-steady-state conditions, PICs were prepared as described above, and movies were acquired as 60 μL of solution containing all components except Cy5-eIF3 or eIF3a and eIF3c was stopped-flow injected to exchange the solution in the flowcell.

### Processing and analysis of smFRET data

Analyses of all single-molecule colocalization and smFRET data were performed using custom-written software and scripts from our laboratory. Fluorescence intensity vs. time trajectories were extracted from movies using vbSCOPE (https://github.com/GonzalezBiophysicsLab/vbscope-paper). Pixels containing fluorescent molecules were identified as local maxima in the average two-point autocorrelation across the movie, using a lag time of 1 frame. The time-dependent intensity from local maxima was determined by fitting a 2D Gaussian point-spread function, using local minima in intensity among surrounding pixels to determine the background associated with each spot. Registration between Cy3 and Cy5 channels was performed using a movie acquired with tethered, dual-labeled DNA oligonucleotides with E_FRET_ ∼ 0.5. An iterative closest point algorithm was applied to determine the best affine transformation between channels, and this transformation was applied to all image stacks acquired on that day.

Intensity trajectories were further processed and analyzed using tMAVEN (https://gonzalezbiophysicslab.github.io/tmaven/).^91^ A constant bleed-through correction (*β* = 0.07) was applied to the Cy5 intensity data (*I_A_*) to give the corrected Cy5 intensity (*I_A,corr_),* where *I_D_* is the Cy3 intensity.

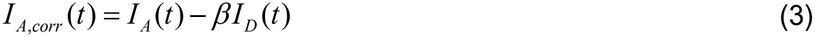

Then, E_FRET_ trajectories were determined from *I_D_* and *I_A,corr_* according to Eq. 4.

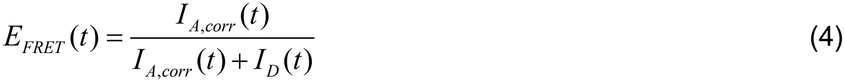

E_FRET_ trajectories with the following features were excluded from further analysis: (1) Signal-to-background ratio less than 1.5, (2) No observed photobleaching of Cy3, (3) Multi-step photobleaching of Cy3, or (4) poor anti-correlation between *I_D_* and *I_A_* based on visual inspection. In the remaining trajectories, Cy3 photobleaching time points were assigned based on visual inspection. For PIC injection experiments, the mRNA loading time point was also assigned based on visual inspection. E_FRET_ trajectories were then idealized using a two-state HMM implemented with the vbFRET algorithm,^92^ where Viterbi paths were clustered using a k-means algorithm.

Rate constants for association and dissociation were determined using survival probability analysis of the corresponding low-E_FRET_ and high-E_FRET_ dwell-time distributions, respectively. Steady-state rate constants were calculated from survival probability analysis from all low-E_FRET_ and high-E_FRET_ dwells in each trajectory. smFRET experiments using Cy3-40S and Cy5-eIF3b, in the absence of eIF5, contained several trajectories characterized by a single high-FRET dwell limited by photobleaching of Cy3-40S. For these trajectories, the high-FRET dwell time was defined as the trajectory length before Cy3-40S photobleaching. These dwell times were included in our survival probability analysis, predominantly contributing to the photobleaching-limited *k_off_* component (Extended Data Fig. 8). For PIC injection experiments with Cy5-eIF5, the initial low-E_FRET_ dwell-time distribution was determined from the time delay between detection of Cy3-Met-tRNA_i_ and FRET with Cy5-eIF5 (Fig. 3e). For PIC injection experiments with Cy5-eIF1, the initial high-E_FRET_ dwell-time distribution was determined from the time delay between simultaneous detection of Cy3-Met-tRNA_i_ and Cy5-eIF1 via FRET and the loss of FRET (Extended Data Fig. 3).

Survival probability curves (*P*) were fit to either single-exponential (Eq. 5a) or bi-exponential decay (Eq. 5b) functions depending on the signal and condition, as noted in the text and Extended Data Figs. 5d and 8, where *A_i/ii_* and *k_i/ii_* correspond to the relative amplitude and rate constant of component *i or ii*.

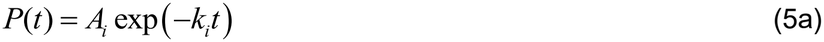

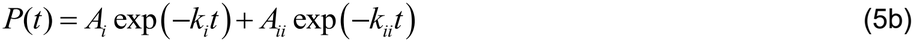

The amplitude-weighted average rate constant (*k_avg_*, Eq. 6) is used to compare across conditions with survival probability curves best described by a bi-exponential decay.

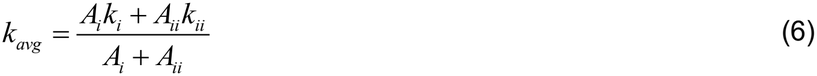

Because eIF3 binding stability varies widely across conditions, multiple imaging conditions were used to determine the *k_off,avg_* values presented in Fig. 5e and Extended Data Fig. 9d. For all conditions, *A_i_* and *A_ii_* were obtained from fits of survival probability curves collected with a shuttering interval of 2 s. Our data indicate that *k_off,ii_* is limited by photobleaching; therefore, *k_off,ii_* was set to the value obtained with a 5 s shuttering interval on mRNAs lacking a start codon for all conditions (Extended Data Fig. 8). For conditions at an AUG or CUG codon without eIF1 or with eIF5 and eIF2•GTP, *k_off,i_* was determined from data collected with continuous illumination and an exposure time of 400 ms. For conditions with eIF1 and without eIF5 at an AUG codon, no difference was found in *k_off,i_* determined from data with time resolutions of 400 ms or 2 s. Therefore, *k_off,i_* was determined from data collected with a 2 s shuttering interval for all other conditions in Fig. 5e.

2D histograms were generated using custom MATLAB scripts to visualize ensemble-averaged E_FRET_ data synchronized to specific time points. For steady-state experiments, data from low-E_FRET_ and high-E_FRET_ dwells, each starting from time zero, were plotted on negative and positive time axes, respectively. Time-bin widths were set to the exposure time or shuttering interval of the experiment, and E_FRET_-bin widths were set to 0.014. A 2D Gaussian filter with a standard deviation of 1.0 was applied to positive and negative-time portions of the histogram. The amplitudes of positive- and negative-time bins were each normalized to the maximum bin value. For PIC injection experiments, time zero of the histograms was set to the time of mRNA loading in each trajectory, and the remainder of the trajectory was binned along positive time bins. Histograms were filtered and normalized as described above.

### Processing and analysis of Cy3-eIF1 and Cy3-eIF5 colocalization data

We processed single-molecule colocalization trajectories from experiments containing Cy3-40S, Cy5-mRNA, and Cy3-eIF1/eIF5 using tMAVEN and custom-written MATLAB scripts. A bleedthrough correction was applied to *I_A_* as described by Eq. 3. For PIC-injection experiments, *I_A_* and *I_D_* trajectories were excluded if Cy5-mRNA was not detected by direct excitation in the first 10 frames of the movie or if multiple FRET events were observed. In conditions where mRNA loading was slow, subsequent movies were acquired in different fields of view and pooled with the initial movie. For these subsequent movies, trajectories containing FRET between Cy3-40S and Cy5-mRNA in the initial frame were excluded. For steady-state experiments, trajectories were excluded if FRET between Cy3-40S and Cy5-mRNA was not observed for at least the first 5 frames. Under all conditions, *I_A_* and *I_D_* trajectories were further filtered to include only those with a signal-to-background ratio greater than 1.5 in *I_A_* (excluding time points with direct excitation of Cy5).

Colocalization trajectories were further processed to isolate the contributions from Cy3-eIF1/eIF5 (Fig. 1c). PIC-injection trajectories were manually trimmed to a time shortly before mRNA loading. Trajectories from all experiments were manually classified based on whether (1) only a single Cy3-eIF1/eIF5 binding event was observed, (2) Cy3-eIF1/eIF5 intensity was only observed prior to photobleaching of Cy3-40S or Cy5-mRNA, (3) Cy3-eIF1/eIF5 intensity was observed before and after photobleaching of Cy3-40S or Cy5-mRNA, or (4) Cy3-eIF1/eIF5 intensity was only observed after photobleaching of Cy3-40S or Cy5-mRNA. Across conditions, most trajectories fell into classes (1) or (3). Then, *I_A_* trajectories were idealized using a two-state HMM with k-means clustering of Viterbi paths. Because most FRET events between Cy3-40S and Cy5-mRNA were truncated by photobleaching of Cy3-40S, the idealized *I_A_* trajectories were used to precisely identify the time window during which Cy3-40S contributes to *I_D_* (*t_FRET_*). Then, a two-state HMM was applied to *I*_D_ trajectories of classes (2) and (3) over *t_FRET_*. The median intensity across low-*I_D_* dwells (*I_D,low_*) was subtracted from the *I*_D_ data within *t_FRET_* in order to remove the Cy3-40S contribution. Then, the full *I*_D_ trajectories were normalized by the median intensity of the Cy3-40S-subtracted high-*I_D_* dwells (*I_D,high_*) to give *I_D,corr_*, where *I_D,sub_* is the full *I*_D_ trajectory with the Cy3-40S contribution subtracted.

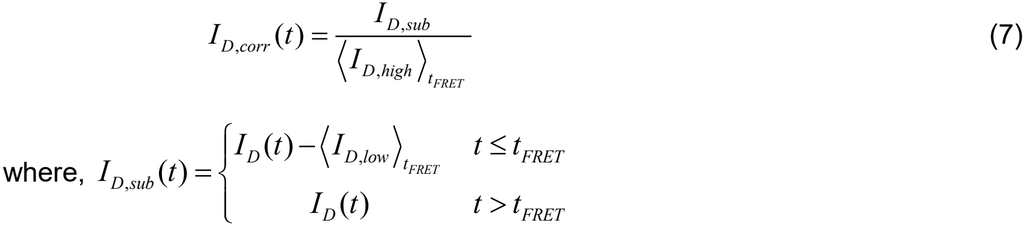

A two-state HMM with k-means clustering of Viterbi paths was applied to the *I_D,corr_* trajectories to identify dwells with Cy3-eIF1/eIF5 bound or unbound. Rate constants were determined from survival analysis of the idealized trajectories as described for smFRET data. For trajectories in class (1), *I_D,corr_* is determined according to eq. 8. *I_D_* was subtracted by its median value within *t_FRET_*. The intensity was then normalized using the median *I_D_* value, scaled by the median E_FRET_ value.

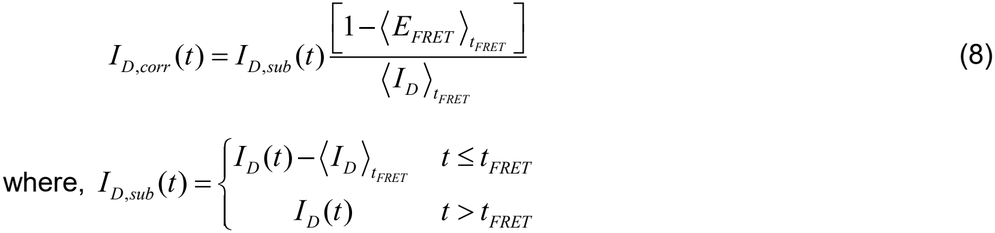

For trajectories in class (4), the *t_FRET_* window was removed, and a two-state HMM was applied to the remaining part of the trajectory.

2D histograms were generated to visualize the ensemble-averaged *I_D,corr_* data, similar to the E_FRET_ data. Time-bin widths were set to the exposure time or shuttering interval of the experiment, and *I_D,corr_*-bin widths were set to 0.02. For PIC-injection experiments, trajectories were smoothed with a Chung-Kennedy filter prior to binning. A 2D Gaussian filter with a standard deviation of 1.0 was applied as for E_FRET_ data.

## Data Availability

All data supporting the findings of this study are available within the manuscript and is Extended Data Figures. The number of trajectories analyzed and kinetic parameters derived from fitting survival-probability curves are available for each experiment in Supplementary Table 1. Donor and acceptor intensity trajectories extracted using vbSCOPE for each experiment prior to filtering and after filtering are available on Zenodo (https://doi.org/10.5281/zenodo.24634595). Raw movie files are available from R.L.G. upon reasonable request. Raw images of native gel-shift and TLC assays are also provided on Zenodo.

## Code Availability

The software used for processing and analysis of single-molecule data is freely available through the Gonzalez Lab Github. MATLAB scripts used for additional data processing and analysis (as noted in methods) are provided with the data on Zenodo.

vbSCOPE: https://github.com/GonzalezBiophysicsLab/vbscope-paper tMAVEN: https://gonzalezbiophysicslab.github.io/tmaven/

## Acknowledgements

This work was supported by funds to R.L.G. from the National Cancer Institute of the National Institutes of Health (R01 CA277727) and the National Institute of General Medical Sciences of the National Institutes of Health (R01 GM084288 and R35 GM153724). B.A. was supported as a Vertex Fellow of the Helen Hay Whitney Foundation. V.S., N.A.I., and R.C.G. were supported by NSF GRFP Fellowships (DGE-2437839, DGE-2036197, DGE-1644869). The authors thank the Columbia University Precision Biomolecular Characterization Facility (PBCF) for maintaining and providing access to equipment used to generate and characterize reagents.

## Author contributions

B.A. and R.L.G. conceptualized the work with input from R.C.G. and N.A.I. B.A. and V.S. generated the materials with contributions from N.A.I. and R.C.G. B.A. performed, analyzed, and interpreted all experiments with input from R.L.G., M.M., and V.S. B.A. and R.L.G. wrote the paper with feedback from all authors.

---

**Extended Data Figure 1.**
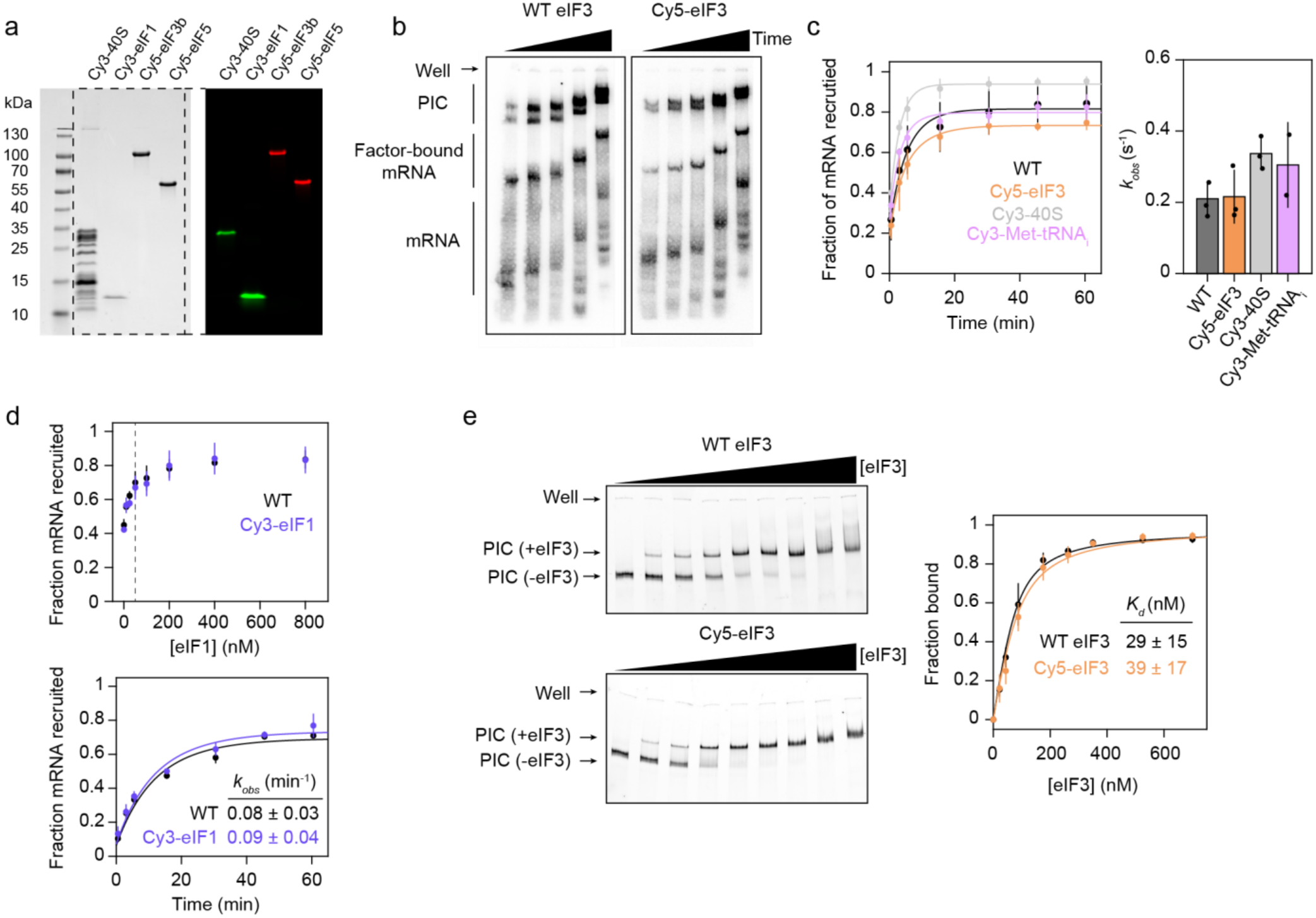
Biochemical characterization of fluorophore-labeled reagents. **a**, SDS-PAGE gel showing purified Cy3-40S, Cy3-eIF1, Cy5-eIF3b, and Cy5-eIF5. The left shows an image after staining with Coomassie R-250 dye, and the right shows images collected with Cy3 (green) and Cy5 (red) excitation before staining. **b,** Native gel-shift assays tracking the time course of [^32^P]-cap-labeled *rpl41a* mRNA with wild-type (WT) reagents and with Cy5-labeled eIF3. **c,** (left) Time courses of mRNA recruitment with WT reagents, Cy5-eIF3b, Cy3-40S, and Cy3-Met-tRNA_i_. Solid lines correspond to mono-exponential fits with the observed rate constant, *k_obs_*. (right) *k_obs_* for each condition. All conditions show a similar extent and rate of recruitment relative to WT reagents. **d,** (top) Fraction of mRNA recruited after 1.5 hours as a function of WT or Cy3-eIF1 concentration. (bottom) Time courses of mRNA recruitment with 50 nM WT eIF1 or 50 nM Cy3-eIF1 (dashed line in top panel), indicating that Cy3-eIF1 functions similarly to WT eIF1 in mRNA recruitment. **e,** Gel-shift assay of eIF3 binding to the PIC where FAM-labeled mRNA is detected. Solid lines indicate fits to a two-state quadratic binding model. The PIC binding affinities (*K_d_*) of unlabeled eIF3 and eIF3 containing Cy5-eIF3b are within error of each other. In **c, d, e**, error bars correspond to the standard deviation across independent replicates. In **c**, *r* = 3 (WT), *r* = 3 (Cy5-eIF3), *r* = 3 (Cy3-40S), *r* = 2 (Cy3-Met-tRNA_i_). In **d** and **e**, *r* = 2 and *r* = 3 for all conditions, respectively.

**Extended Data Figure 2.**
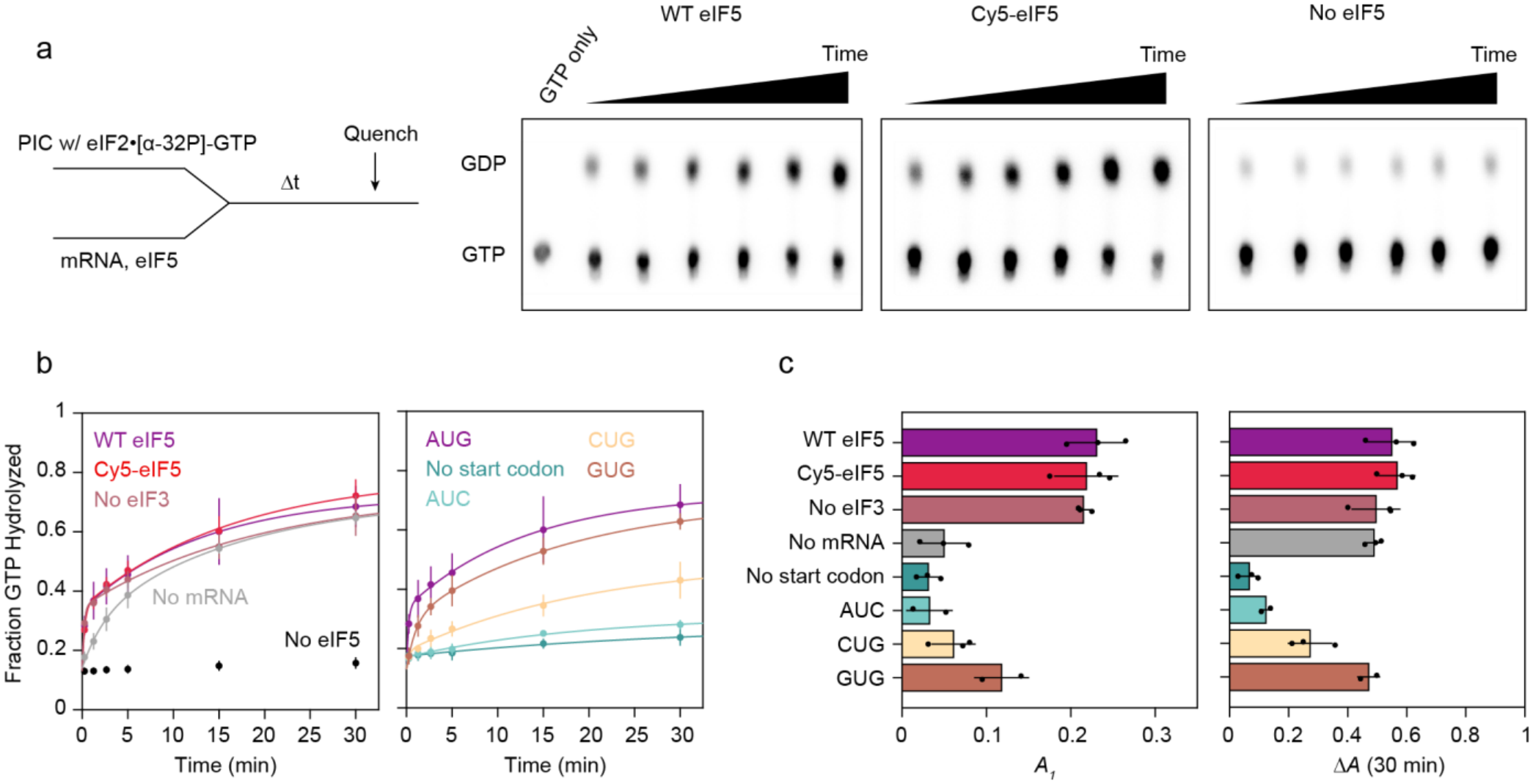
Biochemical characterization of Cy5-eIF5 and codon-dependent GTP hydrolysis by eIF2•GTP. **a**, Measurement of GTP hydrolysis by eIF2•GTP. PICs were prepared with [α-^32^P]-labeled GTP, mixed with mRNA and eIF5, quenched with EDTA, and [α-^32^P]-GTP and [α-^32^P]-GDP were separated using thin-layer chromatography (TLC). **b,** (left) Time courses of GTP hydrolysis with WT reagents or Cy5-eIF5 or in the absence of eIF3, eIF5, or mRNA. When included, eIF5 is the concentration-limiting component for each condition. In the presence of mRNA, a fast component is observed with a timescale unresolved by our assay. Data are fit to bi-exponential decays with an offset (solid lines). Minimal GTP hydrolysis is observed in the absence of eIF5. (right) Time courses for mRNAs with various start codons, showing that mRNAs with poor start codons suppress GTP hydrolysis. **c,** (left) Amplitude of the fast components in **b** (*A_1_*) and (right) difference in GTP hydrolysis after 30 min relative to the condition without eIF5 (*ΔA*). Error bars correspond to the standard deviation across independent replicates. *r = 3* for all conditions except *r* = 2 for mRNAs containing AUC and GUG start codons.

**Extended Data Figure 3.**
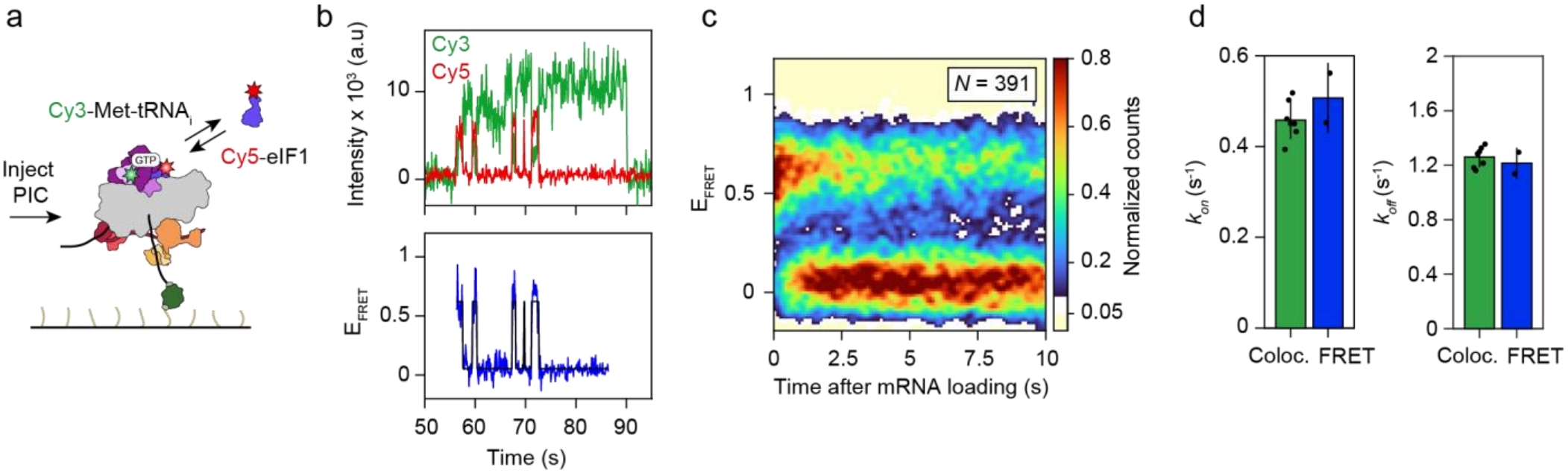
FRET from Cy3-Met-tRNA_i_ to Cy5-eIF1 shows identical eIF1 binding properties as Cy3-eIF1 colocalization. **a**, Schematic of the smFRET experiment used to monitor binding of Cy5-eIF1 to the PIC via FRET from Cy3-Met-tRNA_i_. **b,** Representative (top) Cy3 and Cy5 emission and (bottom) E_FRET_ trajectory using an mRNA with an AUG codon. mRNA loading at ∼57 s manifests as a burst of Cy3 and Cy5 emission. E_FRET_ trajectories were idealized using a 2-state HMM (solid black lines). E_FRET_ is identical for the initial and subsequent Cy5-eIF1 binding events. **c,** Histogram generated from *N* E_FRET_ trajectories and synchronized to the time of mRNA loading. **d,** Values of *k_off_* and *k_on_* for reversible eIF1 binding determined from colocalization (green) and smFRET (blue) assays are within error of one another. Error bars correspond to the standard deviation across independent replicates. *r = 7* for Cy3-eIF1 colocalization, and r = 2 for smFRET experiments.

**Extended Data Figure 4.**
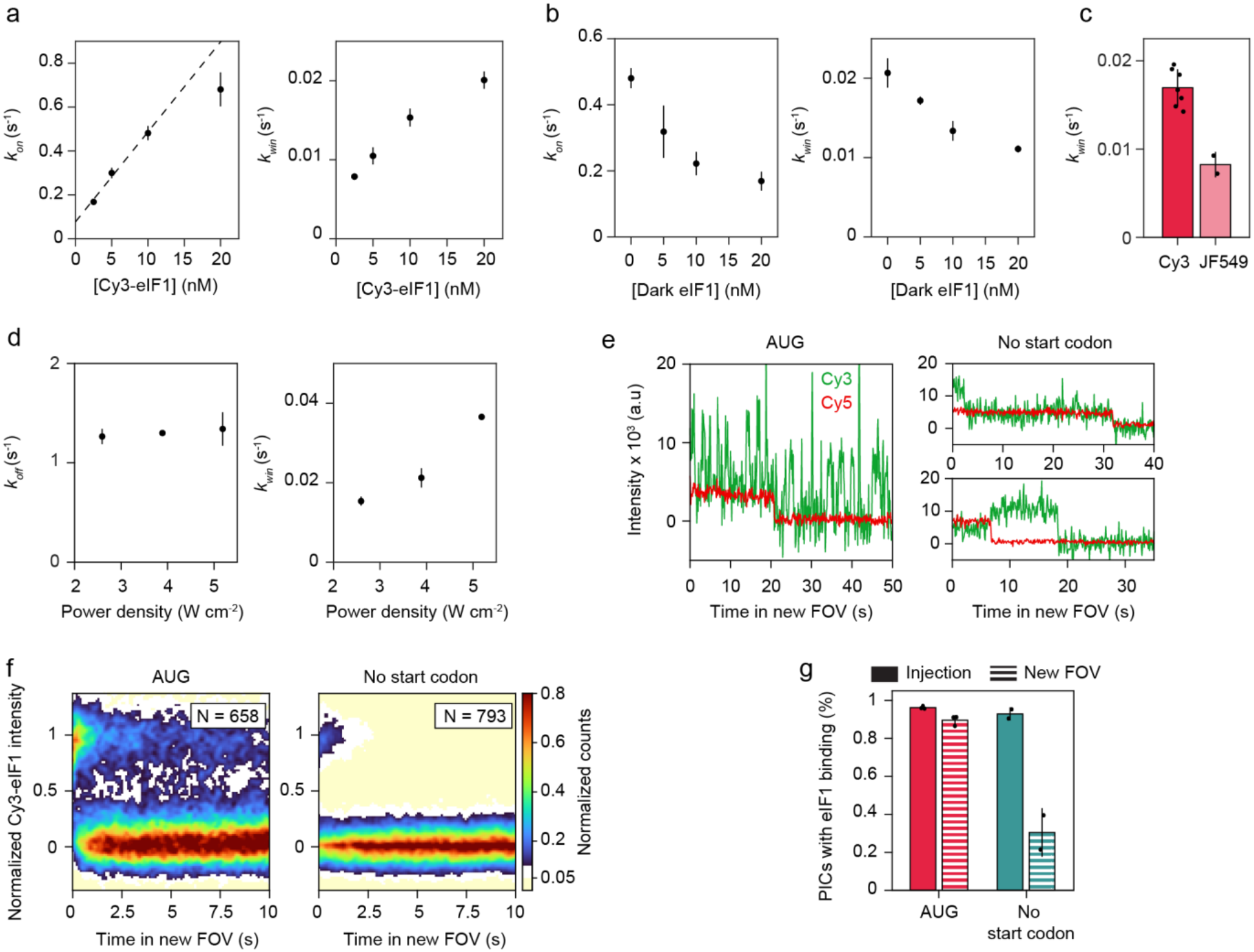
Further characterization of Cy3-eIF1 binding to the PIC. **a**, Dependence of Cy3-eIF1 on rate (*k_on_*) and binding window duration (*k_win_*) on the concentration of Cy3-eIF1. Each rate increased with Cy3-eIF1 concentration. The Cy3-eIF1 association rate constant (*k_a_* = 42 ± 3 μM^-1^ s^-1^) was determined from the slope of a linear fit to *k_on_* from 2.5 – 10 nM (dashed line). **b,** *k_on_* and *k_win_* measured with varying concentrations of unlabeled eIF1, showing that each rate decreases as the concentration of unlabeled eIF1 increases. The concentration of Cy3-eIF1 was 10 nM. **c,** Comparison of *k_win_* from experiments with Cy3-labeled eIF1 and Janelia Fluor 549 (JF549)-labeled eIF1. **d,** Cy3-eIF1 off rate (*k_off_*) and *k_win_* measured as a function of laser excitation power density at the sample, showing that *k_win_* is sensitive to excitation power. **e,** Representative trajectories with mRNAs (left) containing an AUG start codon and (right) lacking a start codon measured after switching to a new field of view (FOV), ten minutes after introducing PICs into the flowcell. Trajectories (top) with and (bottom) without Cy3-eIF1 still bound are observed in significant population for mRNAs lacking a start codon. The trends of *k_win_* in **a-d** and the observation of reversible Cy3-eIF1 binding in a new FOV suggests that photoexcitation of Cy3-eIF1 on the PIC induces a photochemical process that either renders it stably bound to the PIC or prevents subsequent Cy3-eIF1 molecules from binding. **f,** Histograms generated from Cy3-eIF1 signals across *N* trajectories for the conditions shown in **e**. **g,** Percentage of trajectories with mRNA loading where Cy3-eIF1 colocalization is detected. Solid bars are from pre-steady state conditions (data in Fig. 1) while open bars are determined from movies collected after switching to a new field of view. In **a, b, c, d, g**, error bars correspond to the standard deviation across independent replicates. *r* = 3 in **a**. *r* = 2 in **b**. *r* = 3 in **d**.

**Extended Data Figure 5.**
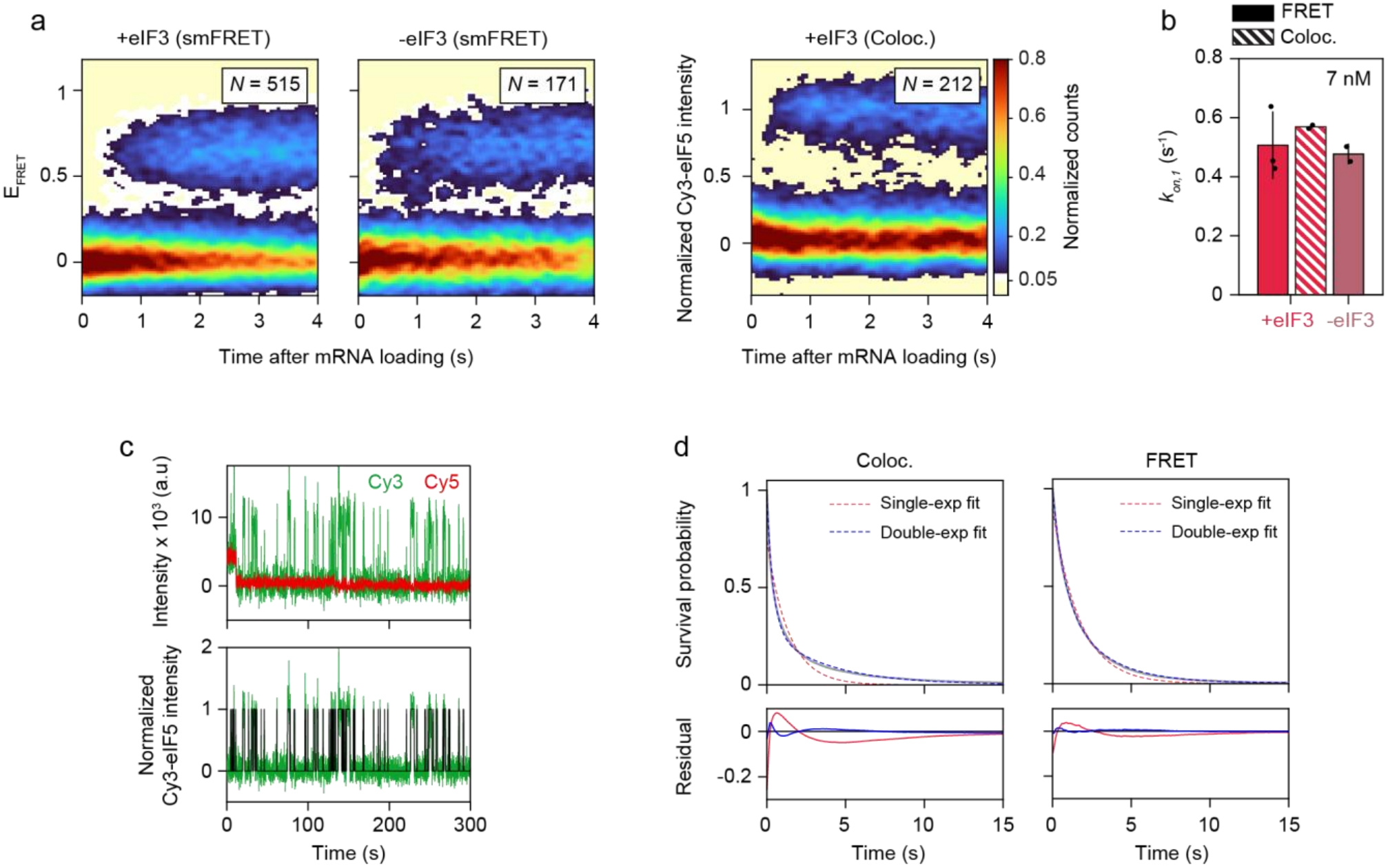
Additional characterization of eIF5 PIC binding. **a**, Histograms generated from *N* trajectories synchronized to the time of mRNA loading that track (left) FRET between Cy3-Met-tRNA_i_ and Cy5-eIF5 (Fig. 3e) and (right) Cy3-eIF5 colocalization. Data were acquired continuously with a 60 ms exposure time. **b,** *k_on,1_* values measured with 7 nM Cy5-eIF5 via smFRET and Cy3-eIF5 colocalization. Error bars correspond to the standard deviation across independent replicates. *r* = 3 (+eIF3; FRET), *r* = 2 (+eIF3; colocalization), *r* = 2 (-eIF3; FRET). **c,** Representative steady-state (top) Cy3 and Cy5 and (bottom) extracted Cy3-eIF5 trajectories in the presence of eIF3. Data were acquired continuously with a 100 ms exposure time. Cy3-eIF5 trajectories were idealized with a two-state HMM (black line). **d,** Survival probability curves of the eIF5-bound state determined from (left) colocalization and (right) smFRET data with an AUG codon and in the presence of eIF3. Each curve was best described by a bi-exponential decay as visualized by the residual between data and fits.

**Extended Data Figure 6.**
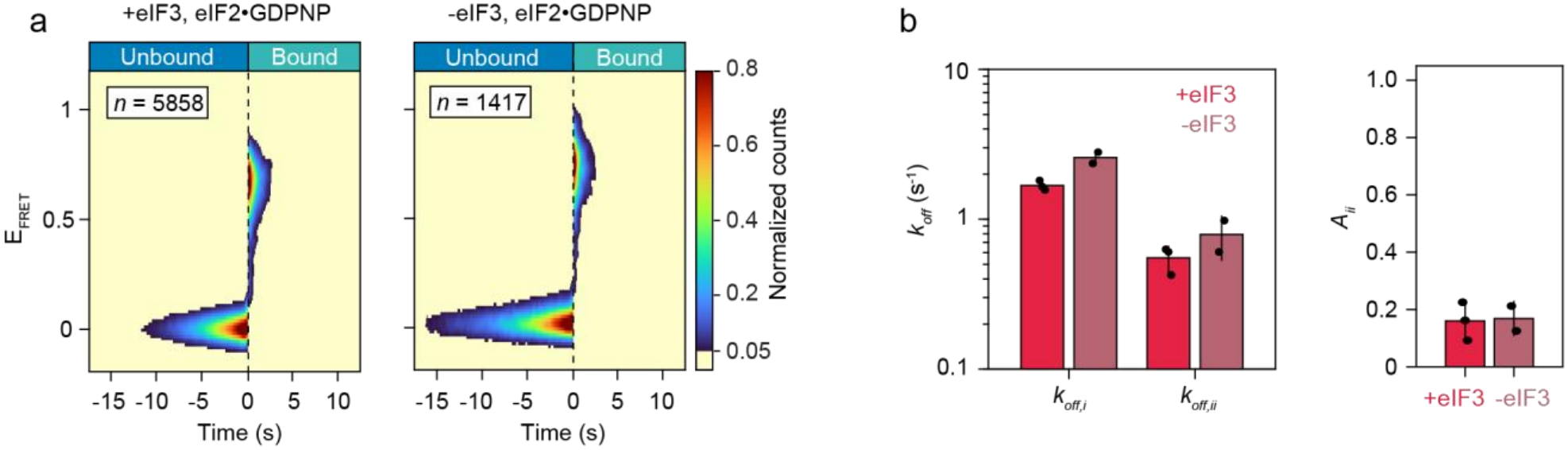
eIF5 binding stability has minor sensitivity to GTP hydrolysis by eIF2•GTP and the presence of eIF3. **a**, Histograms generated from *n* Cy5-eIF5 FRET events with Cy3-Met-tRNA_i_ using eIF2•GDPNP in the (left) presence and (right) absence of eIF3. Data are synchronized as in Fig. 4a. **b,** (left) Steady-state *k_off,i_* and *k_off,ii_* determined from smFRET experiments with and without eIF3. Rate constants were extracted from bi-exponential fits to survival probability curves of the eIF5-bound state. (Right) The normalized amplitude of the *k_off,ii_* component (*A_ii_*) for each condition. Error bars correspond to the standard deviation across independent replicates. *r* = 3 (+eIF3) and r = 2 (-eIF3).

**Extended Data Figure 7.**
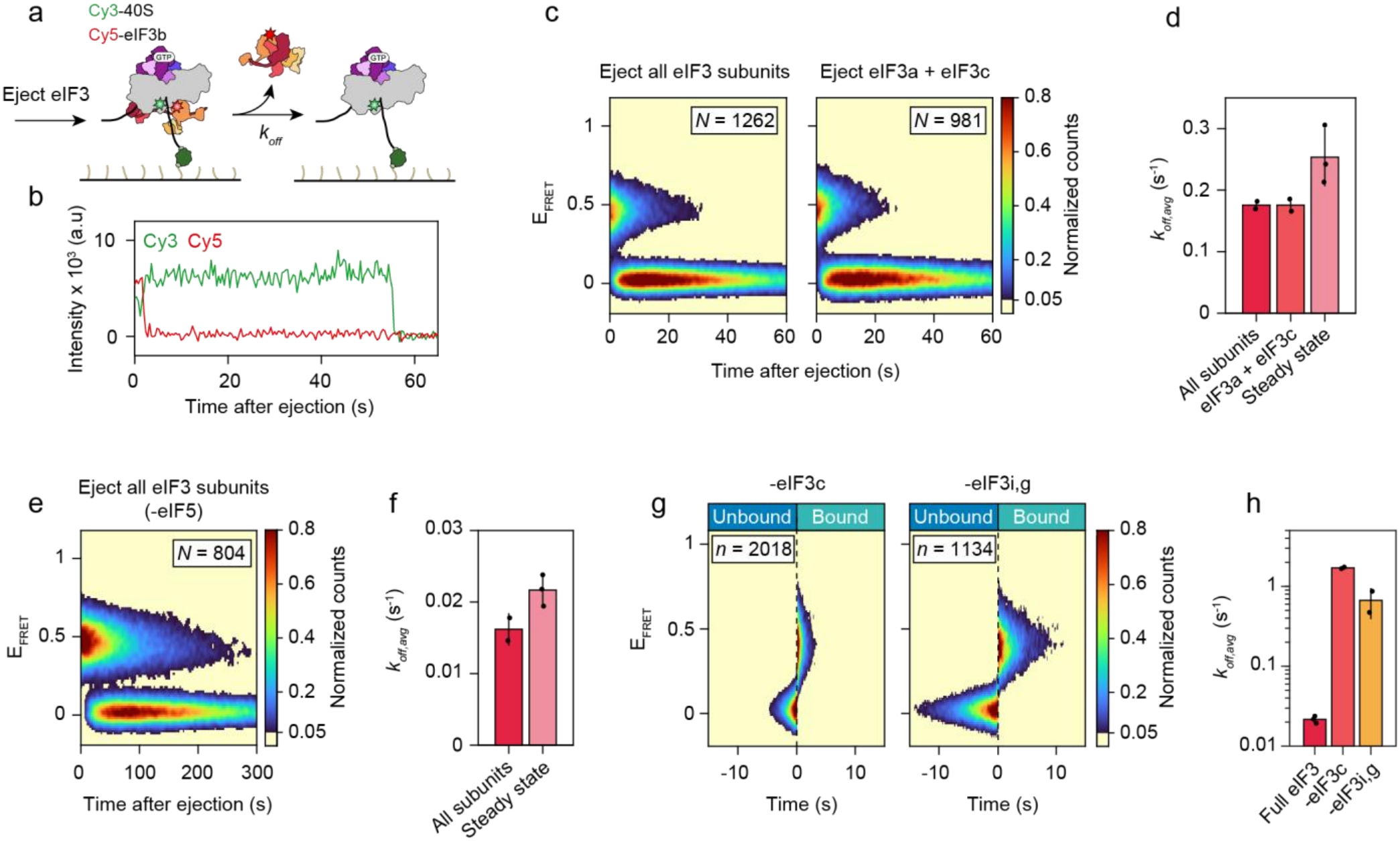
The full eIF3 complex comes off and on the PIC. **a**, Schematic of the smFRET experiment monitoring dissociation of Cy5-eIF3 from the PIC under pre-steady state conditions. **b,** Representative Cy3 and Cy5 emission trajectories from an experiment where, in the presence of eIF5, only eIF3a and eIF3c were ejected from the flowcell. FRET is lost within a few seconds and not observed for the remainder of the trajectory, indicating dissociation of Cy5-eIF3 from the PIC. **c,** Histograms generated from *N* smFRET trajectories following ejection of (left) all eIF3 subunits or (right) just eIF3a and eIF3c. Data are synchronized to the time of eIF3 ejection and were acquired under continuous illumination with an exposure time of 400 ms. eIF5 was present in both experiments. **d,** *k_off,avg_* is identical for each experiment in **c** and similar to the steady state rate determined under the same condition (Fig. 5). **e,** Histogram generated from experiment where all eIF3 subunits were ejected in the absence of eIF5. Data were acquired with an exposure time of 400 ms and a shuttering interval of 2 s. **f,** *k_off,avg_* is similar under pre-steady state and steady state conditions. **g,** Histograms generated from *n* Cy5-eIF3 binding events with complexes that lacked (left) eIF3i,3g or (right) eIF3c. Data were synchronized as in Fig. 5c and acquired under steady state conditions with continuous illumination and a 100 ms exposure time. **h,** *k_off_,_avg_* obtained for each eIF3 subcomplex in **g**. In **d**, **f**, and **h**, error bars correspond to the standard deviation across independent replicates. In **d** and **f**, *r* = 2 for eIF3 ejection experiments, and *r* = 3 for steady state experiments. In **h**, *r* = 2.

**Extended Data Figure 8.**
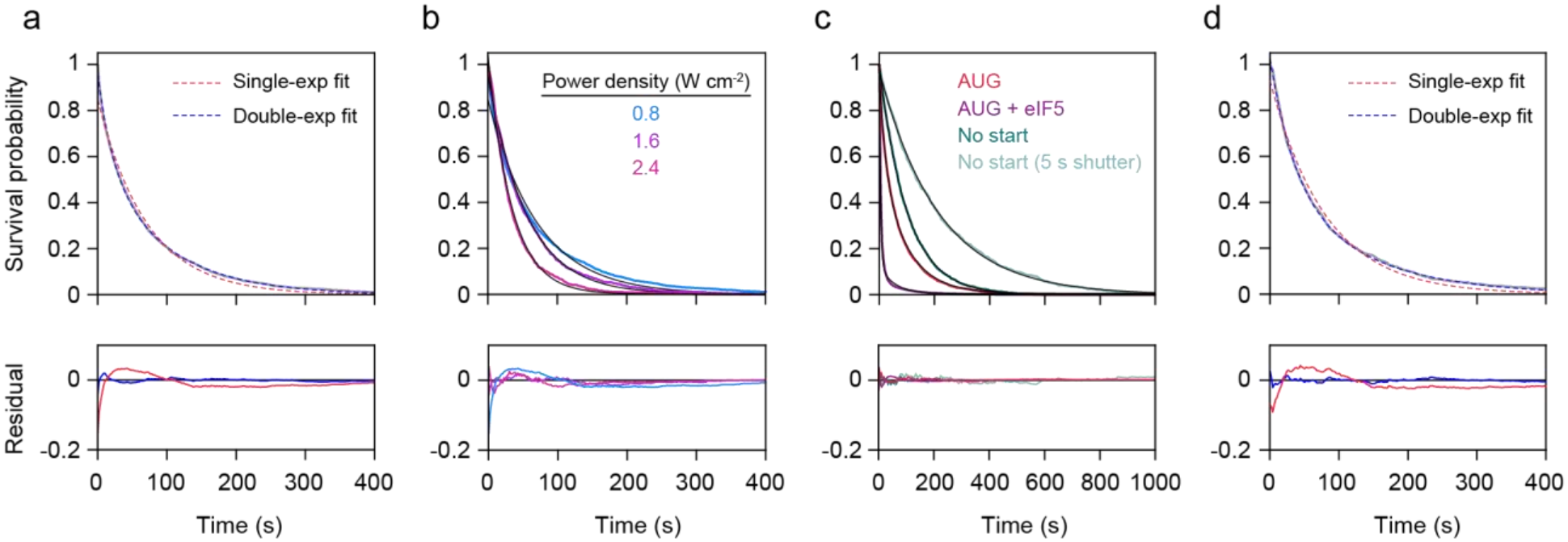
eIF3 dissociates from the PIC via multiple timescales. **a**, Survival probability of the eIF3-bound state obtained at an AUG codon in the absence of eIF5. Comparison of mono- and bi-exponential decay fits indicates that the data are best described by a bi-exponential decay. **b,** Survival probability of the eIF3-bound state measured with different laser-excitation powers. Fits to single-exponential decays are shown (black lines). The amplitude of the slow component decreases with increasing laser power, indicating that its timescale is limited by photobleaching of the fluorophores. **c,** Survival probability under various conditions. Data at an AUG codon with and without eIF5 are best described by a bi-exponential decay while data without a start codon are best described by a single-exponential decay. Without a start codon, *k_off_* is extended from 0.0096 ± 0.0004 s^-1^ with a 2 s shuttering interval to 0.0047 ± 0.0012 s^-1^ with a 5 s shuttering interval, further supporting that this timescale is limited by fluorophore photobleaching under our conditions. **d,** Same as panel **a** but for the eIF3-ejection experiment shown in Extended Data Fig. 7e.

**Extended Data Figure 9.**
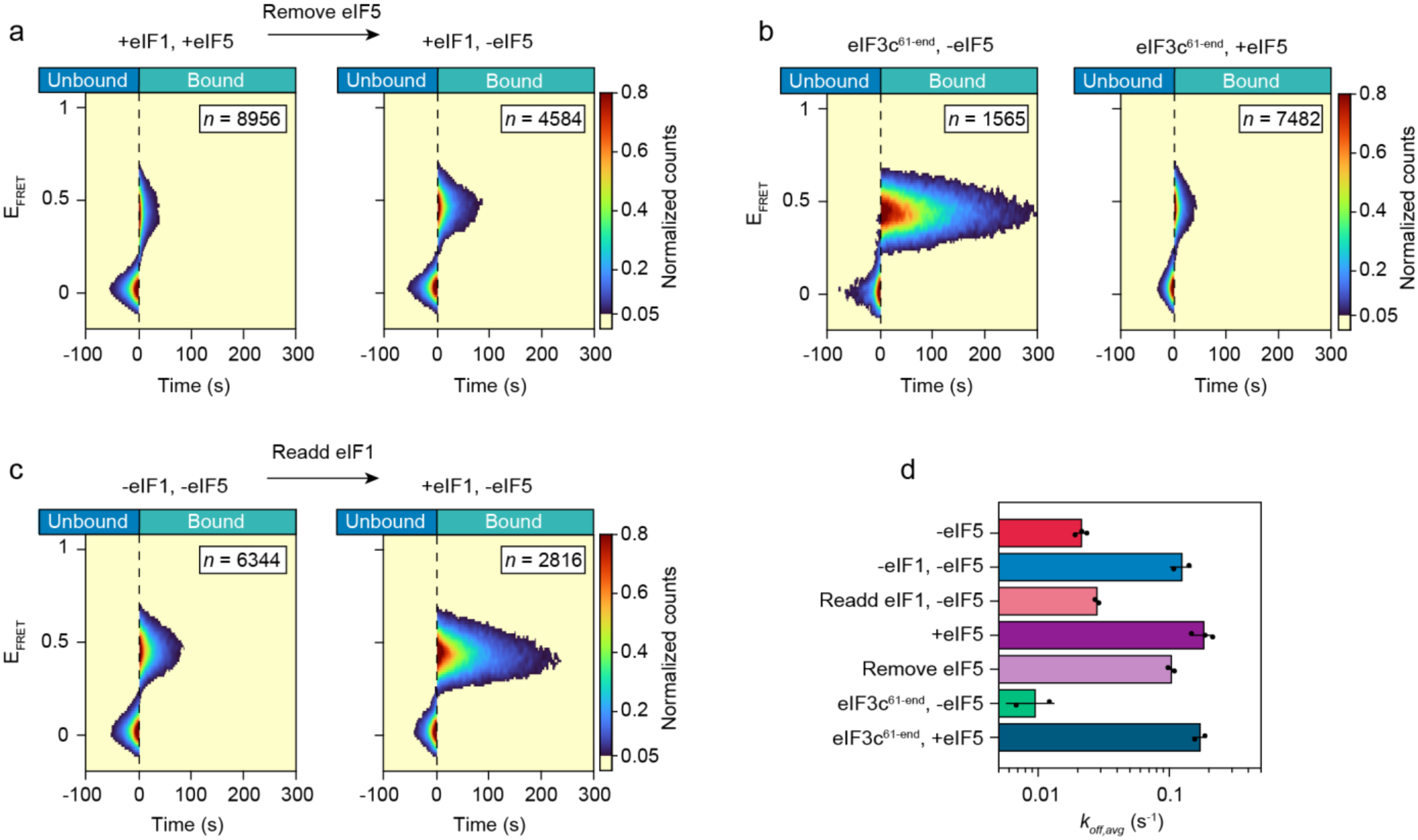
eIF5 destabilizes eIF3 binding primarily through stimulating GTP hydrolysis by eIF2•GTP rather than through a direct interaction. **a**, Histograms generated from *n* Cy5-eIF3 binding events showing that the effect of eIF5 on eIF3 stability is irreversible in the presence of eIF2•GTP. **b,** Histograms from experiments using a mutant of eIF3c lacking the first 60 residues (eIF3c^61-end^), which is the reported binding domain for eIF5.^13^ The stability of eIF3 (left) without and (right) with eIF5 resembles that of WT eIF3. **c,** Histograms for conditions where eIF1 was (left) ejected from the flowcell after start-codon selection and (right) re-added after ejection, demonstrating that eIF1 has a reversible effect on eIF3 stability. **d,** *k_off,avg_* for the conditions shown in panels **a-c**.

**Extended Data Figure 10.**
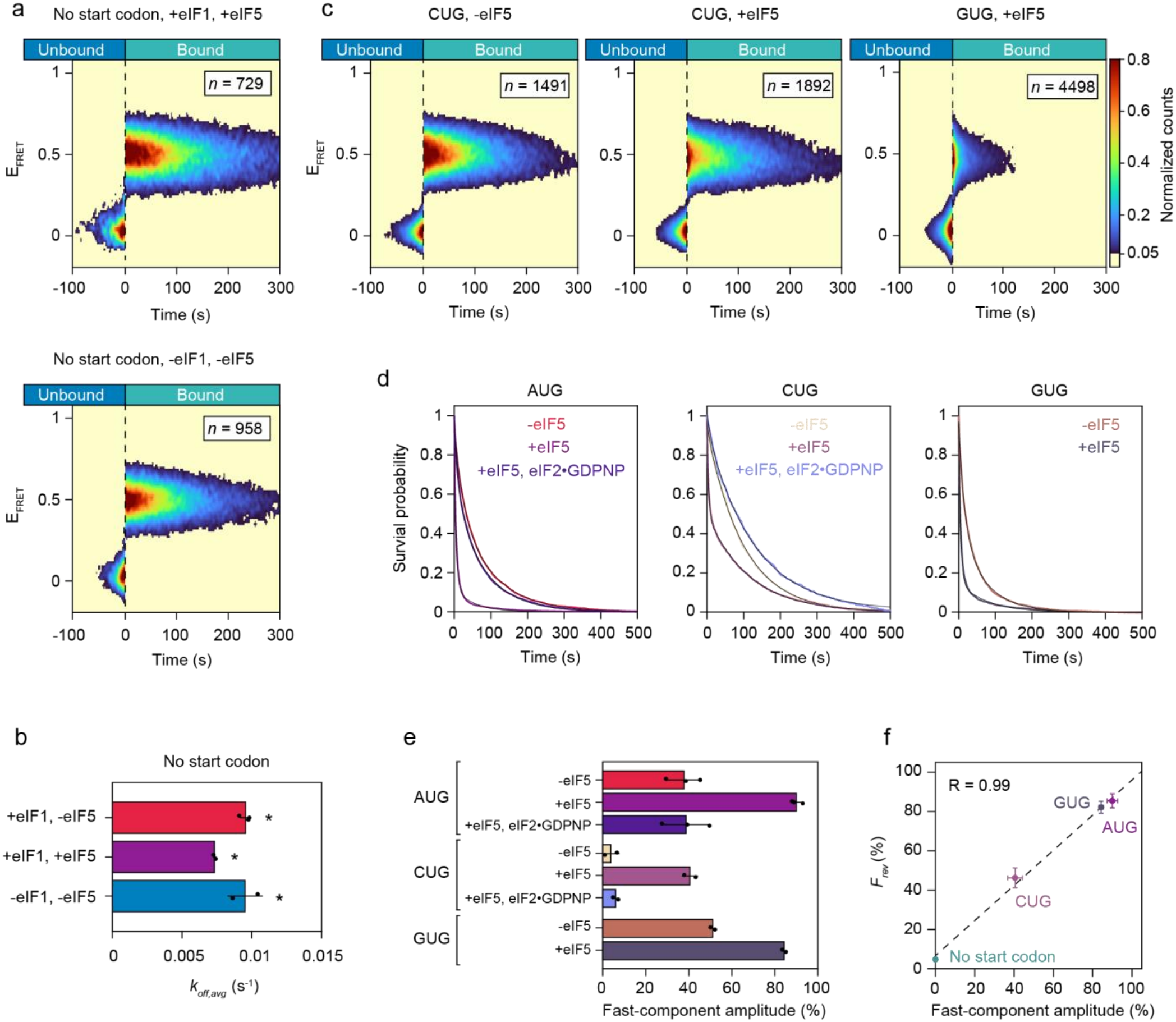
eIF3 destabilization requires start-codon recognition. **a**, Histograms generated from *n* Cy5-eIF3 binding events showing that the presence of eIF5 or the absence of eIF1 has a negligible effect on eIF3 stability without a start codon. **b,** The rate of eIF3 dissociation is photobleaching-limited under all measured conditions without a start codon. **c,** Histograms from experiments with mRNAs containing a CUG start codon with or without eIF5 and with a GUG start codon with eIF5. **d,** Survival probability curves of eIF3 dissociation time comparing the effect of eIF5 at AUG, CUG, and GUG start codons. Solid lines correspond to fits to bi-exponential decay functions. **e,** Percent amplitudes of the fast-time component from fits in **d**. **f,** Scatter plot showing the high correlation (R = 0.99) between the fast-time component amplitude with eIF5 and the fraction of trajectories exhibiting reversible Cy3-eIF1 binding (*F_rev_*, Fig. 1e) across mRNAs with different start codons. The dashed line indicates a linear fit. This correlation demonstrates a link between start-codon recognition and subsequent destabilization of eIF3 binding after GTP hydrolysis by eIF2•GTP.

## References

1. Dever, T. E., Kinzy, T. G. & Pavitt, G. D. Mechanism and Regulation of Protein Synthesis in *Saccharomyces cerevisiae*. Genetics 203, 65–107 (2016).

2. Dever, T. E., Ivanov, I. P. & Hinnebusch, A. G. Translational regulation by uORFs and start codon selection stringency. Genes Dev. 37, 474–489 (2023).

3. Hinnebusch, A. G. The scanning mechanism of eukaryotic translation initiation. Annu. Rev. Biochem. 83, 779–812 (2014).

4. Asano, K. Why is start codon selection so precise in eukaryotes? Translation 2, e28387 (2014).

5. May, G. E. et al. Unraveling the influences of sequence and position on yeast uORF activity using massively parallel reporter systems and machine learning. eLife 12, e69611 (2023).

6. Clements, J. M., Laz, T. M. & Sherman, F. Efficiency of Translation Initiation by Non-AUG Codons in *Saccharomyces cerevisiae*. Mol. Cell. Biol. 8, 4533–4536 (1988).

7. Kolitz, S. E., Takacs, J. E. & Lorsch, J. R. Kinetic and thermodynamic analysis of the role of start codon/anticodon base pairing during eukaryotic translation initiation. RNA 15, 138–152 (2009).

8. Kulkarni, S. D. et al. Temperature-dependent regulation of upstream open reading frame translation in S. cerevisiae. BMC Biol. 17, 101 (2019).

9. Kameda, T., Asano, K. & Togashi, Y. Free energy landscape of RNA binding dynamics in start codon recognition by eukaryotic ribosomal pre-initiation complex. PLoS Comput. Biol. 17, e1009068 (2021).

10. Lind, C. & Åqvist, J. Principles of start codon recognition in eukaryotic translation initiation. Nucleic Acids Res 44, 8425–8432 (2016).

11. Nanda, J. S., Saini, A. K., Muñoz, A. M., Hinnebusch, A. G. & Lorsch, J. R. Coordinated Movements of Eukaryotic Translation Initiation Factors eIF1, eIF1A, and eIF5 Trigger Phosphate Release from eIF2 in Response to Start Codon Recognition by the Ribosomal Preinitiation Complex*. J. Biol. Chem. 288, 5316–5329 (2013).

12. Valášek, L., Nielsen, K. H., Zhang, F., Fekete, C. A. & Hinnebusch, A. G. Interactions of Eukaryotic Translation Initiation Factor 3 (eIF3) Subunit NIP1/c with eIF1 and eIF5 Promote Preinitiation Complex Assembly and Regulate Start Codon Selection. Mol. Cell. Biol. 24, 9437–9455 (2004).

13. Karásková, M. et al. Functional Characterization of the Role of the N-terminal Domain of the c/Nip1 Subunit of Eukaryotic Initiation Factor 3 (eIF3) in AUG Recognition. J. Biol. Chem. 287, 28420–28434 (2012).

14. Grosely, R. et al. eIF1 and eIF5 dynamically control translation start site fidelity. Nat. Struct. Mol. Biol. 32, 2308–2318 (2025).

15. Thakur, A., Marler, L. & Hinnebusch, A. G. A network of eIF2β interactions with eIF1 and Met-tRNAi promotes accurate start codon selection by the translation preinitiation complex. Nucleic Acids Res. 47, 2574– 2593 (2019).

16. Martin-Marcos, P. et al. eIF1A residues implicated in cancer stabilize translation preinitiation complexes and favor suboptimal initiation sites in yeast. eLife 6, e31250 (2017).

17. Martin-Marcos, P., Cheung, Y.-N. & Hinnebusch, A. G. Functional Elements in Initiation Factors 1, 1A, and 2β Discriminate against Poor AUG Context and Non-AUG Start Codons. Mol. Cell. Biol. 31, 4814–4831 (2011).

18. Dong, J. et al. Conserved residues in yeast initiator tRNA calibrate initiation accuracy by regulating preinitiation complex stability at the start codon. Genes Dev. 28, 502–520 (2014).

19. She, R., Luo, J. & Weissman, J. S. Translational fidelity screens in mammalian cells reveal eIF3 and eIF4G2 as regulators of start codon selectivity. Nucleic Acids Res. 51, 6355–6369 (2023).

20. Zhou, F., Zhang, H., Kulkarni, S. D., Lorsch, J. R. & Hinnebusch, A. G. eIF1 discriminates against suboptimal initiation sites to prevent excessive uORF translation genome-wide. RNA 26, 419–438 (2020).

21. McGillivray, P. et al. A comprehensive catalog of predicted functional upstream open reading frames in humans. Nucleic Acids Res. 46, 3326–3338 (2018).

22. Ly, J. et al. Nuclear release of eIF1 restricts start-codon selection during mitosis. Nature 635, 490–498 (2024).

23. Dasgupta, A. & Prensner, J. R. Upstream open reading frames: new players in the landscape of cancer gene regulation. NAR Cancer 6, zcae023 (2024).

24. Obayashi, E. et al. Molecular Landscape of the Ribosome Pre-initiation Complex during mRNA Scanning: Structural Role for eIF3c and Its Control by eIF5. Cell Rep. 18, 2651–2663 (2017).

25. Thakur, A. & Hinnebusch, A. G. eIF1 Loop 2 interactions with Met-tRNA _i_ control the accuracy of start codon selection by the scanning preinitiation complex. Proc. Natl. Acad. Sci. U.S.A. 115, (2018).

26. Thakur, A., Gaikwad, S., Vijjamarri, A. K. & Hinnebusch, A. G. eIF2α interactions with mRNA control accurate start codon selection by the translation preinitiation complex. Nucleic Acids Res. 48, 10280–10296 (2020).

27. Dong, J., et al. Rps3/uS3 promotes mRNA binding at the 40S ribosome entry channel and stabilizes preinitiation complexes at start codons. Proc. Natl. Acad. Sci. U.S.A. 114, (2017).

28. Gupta, N., Bag, I., Visweswaraiah, J., Hinnebusch, A. & Thakur, A. Distinct uS11/Rps14 interactions with the translation preinitiation complex differentially alter the accuracy of start codon recognition. Nucleic Acids Res. 53, gkaf163 (2025).

29. Llácer, J. L. et al. Large-scale movement of eIF3 domains during translation initiation modulate start codon selection. Nucleic Acids Res. 49, 11491–11511 (2021).

30. Villamayor-Belinchón, L., Sharma, P., Gordiyenko, Y., Llácer, J. L. & Hussain, T. Structural basis of AUC codon discrimination during translation initiation in yeast. Nucleic Acids Res. 52, 11317–11335 (2024).

31. Llácer, J. L. et al. Conformational Differences between Open and Closed States of the Eukaryotic Translation Initiation Complex. Mol. Cell 59, 399–412 (2015).

32. Llácer, J. L. et al. Translational initiation factor eIF5 replaces eIF1 on the 40S ribosomal subunit to promote start-codon recognition. eLife 7, e39273 (2018).

33. Yi, S. H. et al. Conformational rearrangements upon start codon recognition in human 48S translation initiation complex. Nucleic Acids Research 50, 5282–5298 (2022).

34. Petrychenko, V. et al. Structural basis for translational control by the human 48S initiation complex. Nat. Struct. Mol. Biol. 32, 62–72 (2024).

35. Saini, A. K. et al. Eukaryotic translation initiation factor eIF5 promotes the accuracy of start codon recognition by regulating Pi release and conformational transitions of the preinitiation complex. Nucleic Acids Res. 42, 9623–9640 (2014).

36. Lapointe, C. P. et al. eIF5B and eIF1A reorient initiator tRNA to allow ribosomal subunit joining. Nature 607, 185–190 (2022).

37. McGuire, S. F. et al. A codon-sensitive conformational switch gates commitment to translation start sites. Preprint at 10.64898/2026.03.24.713952 (2026).

38. Algire, M. A., Maag, D. & Lorsch, J. R. Pi Release from eIF2, Not GTP Hydrolysis, Is the Step Controlled by Start-Site Selection during Eukaryotic Translation Initiation. Mol. Cell 20, 251–262 (2005).

39. Maag, D., Algire, M. A. & Lorsch, J. R. Communication between Eukaryotic Translation Initiation Factors 5 and 1A within the Ribosomal Pre-initiation Complex Plays a Role in Start Site Selection. J. Mol. Biol. 356, 724–737 (2006).

40. Nanda, J. S. et al. eIF1 Controls Multiple Steps in Start Codon Recognition during Eukaryotic Translation Initiation. J. Mol. Biol. 394, 268–285 (2009).

41. Maag, D., Fekete, C. A., Gryczynski, Z. & Lorsch, J. R. A Conformational Change in the Eukaryotic Translation Preinitiation Complex and Release of eIF1 Signal Recognition of the Start Codon. Mol. Cell 17, 265–275 (2005).

42. Pestova, T. V. & Kolupaeva, V. G. The roles of individual eukaryotic translation initiation factors in ribosomal scanning and initiation codon selection. Genes Dev. 16, 2906–2922 (2002).

43. Gentry, R. C. et al. Dynamic redistribution of eIF4F controls cap-dependent translation initiation. Preprint at 10.64898/2026.06.21.733607 (2026).

44. Villa, N., Do, A., Hershey, J. W. B. & Fraser, C. S. Human Eukaryotic Initiation Factor 4G (eIF4G) Protein Binds to eIF3c, -d, and -e to Promote mRNA Recruitment to the Ribosome. J. Biol. Chem. 288, 32932–32940 (2013).

45. Yourik, P. et al. Yeast eIF4A enhances recruitment of mRNAs regardless of their structural complexity. eLife 6, e31476 (2017).

46. Echeverría Aitken, C., et al. Eukaryotic translation initiation factor 3 plays distinct roles at the mRNA entry and exit channels of the ribosomal preinitiation complex. eLife 5, e20934 (2016).

47. Wagner, S. et al. Selective Translation Complex Profiling Reveals Staged Initiation and Co-translational Assembly of Initiation Factor Complexes. Mol. Cell 79, 546–560.e7 (2020).

48. Ide, N. A., Noorwez, S., Xu, C. & Aitken, C. E. eIF3: a critical player in mRNA recruitment to the ribosome with emerging roles across translation. Biochem. Soc. Trans. 53, 1527–1541 (2025).

49. Valášek, L. S., et al. Survey and summary: Embraced by eIF3: Structural and functional insights into the roles of eIF3 across the translation cycle. Nucleic Acids Res. 45, 10948–10968 (2017).

50. Chiu, W.-L. et al. The C-Terminal Region of Eukaryotic Translation Initiation Factor 3a (eIF3a) Promotes mRNA Recruitment, Scanning, and, Together with eIF3j and the eIF3b RNA Recognition Motif, Selection of AUG Start Codons. Mol. Cell. Biol. 30, 4415–4434 (2010).

51. Cuchalová, L. et al. The RNA Recognition Motif of Eukaryotic Translation Initiation Factor 3g (eIF3g) Is Required for Resumption of Scanning of Posttermination Ribosomes for Reinitiation on *GCN4* and Together with eIF3i Stimulates Linear Scanning. Mol. Cell. Biol. 30, 4671–4686 (2010).

52. Mohammad, M. P., Munzarová Pondělíčková, V., Zeman, J., Gunišová, S. & Valášek, L. S. *In vivo* evidence that eIF3 stays bound to ribosomes elongating and terminating on short upstream ORFs to promote reinitiation. Nucleic Acids Res. 45, 2658–2674 (2017).

53. Valášek, L. et al. The yeast eIF3 subunits TIF32/a, NIP1/c, and eIF5 make critical connections with the 40S ribosome in vivo. Genes Dev. 17, 786–799 (2003).

54. Zottig, X., Huang, C.-Y., Seraj, Z., Grigorieff, N. & Korostelev, A. A. Structural basis for non-AUG translation regulation by 5MPs. Sci. Adv. 12, eaeg5840 (2026).

55. Fletcher, C. M., Pestova, T. V., Hellen, C. U. T. & Wagner, G. Structure and interactions of the translation initiation factor eIF1. EMBO J. 18, 2631–2637 (1999).

56. Sokabe, M. & Fraser, C. S. Human Eukaryotic Initiation Factor 2 (eIF2)-GTP-Met-tRNAi Ternary Complex and eIF3 Stabilize the 43 S Preinitiation Complex. J. Biol. Chem. 289, 31827–31836 (2014).

57. Ide, N. A., et al. The eIF3a subunit drives RNA binding within the eIF3 complex. Preprint at 10.1101/2024.04.25.581977 (2026).

58. De La Fuente, B. S. et al. Novel insights into the assembly of the yeast translation initiation multifactor complex: The critical role of EIF5. Protein Sci. 35, e70550 (2026).

59. Trčka, F. et al. Human eIF3 and eIF5 coordinate AUG recognition to sustain energy homeostasis. Preprint at 10.64898/2026.11.21.768280 (2026).

60. Wagner, S., Herrmannová, A., Malík, R., Peclinovská, L. & Valášek, L. S. Functional and Biochemical Characterization of Human Eukaryotic Translation Initiation Factor 3 in Living Cells. Mol. Cell. Biol. 34, 3041– 3052 (2014).

61. Lin, Y. et al. eIF3 Associates with 80S Ribosomes to Promote Translation Elongation, Mitochondrial Homeostasis, and Muscle Health. Mol. Cell 79, 575–587.e7 (2020).

62. Zeman, J. et al. Binding of eIF3 in complex with eIF5 and eIF1 to the 40S ribosomal subunit is accompanied by dramatic structural changes. Nucleic Acids Res. 47, 8282–8300 (2019).

63. Khoshnevis, S., Hauer, F., Milón, P., Stark, H. & Ficner, R. Novel insights into the architecture and protein interaction network of yeast eIF3. RNA 18, 2306–2319 (2012).

64. Mitchell, S. F. et al. The 5′-7-Methylguanosine Cap on Eukaryotic mRNAs Serves Both to Stimulate Canonical Translation Initiation and to Block an Alternative Pathway. Mol. Cell 39, 950–962 (2010).

65. Acker, M. G. et al. Kinetic Analysis of Late Steps of Eukaryotic Translation Initiation. J. Mol. Biol. 385, 491–506 (2009).

66. Pisarev, A. V. et al. Specific functional interactions of nucleotides at key^-^3 and^+^ 4 positions flanking the initiation codon with components of the mammalian 48S translation initiation complex. Genes Dev. 20, 624– 636 (2006).

67. Sokabe, M. et al. A ribosomal kinetic checkpoint governs selective mRNA recruitment. Preprint at 10.64898/2026.06.12.731988 (2026).

68. Hong, H. J., Zhang, A. L., Conn, A. B., Blaha, G. & O’Leary, S. E. Single-molecule tracking reveals dynamic regulation of ribosomal scanning. Sci. Adv. 10, eadm9801 (2024).

69. Rezende, A. M. et al. The translation initiation complex eIF3 in trypanosomatids and other pathogenic excavates – identification of conserved and divergent features based on orthologue analysis. BMC Genom. 15, 1175 (2014).

70. She, R., Luo, J. & Weissman, J. S. Translational fidelity screens in mammalian cells reveal eIF3 and eIF4G2 as regulators of start codon selectivity. Nucleic Acids Res. 51, 6355–6369 (2023).

71. Szamecz, B. et al. eIF3a cooperates with sequences 5′ of uORF1 to promote resumption of scanning by post-termination ribosomes for reinitiation on *GCN4* mRNA. Genes Dev. 22, 2414–2425 (2008).

72. Munzarová, V. et al. Translation Reinitiation Relies on the Interaction between eIF3a/TIF32 and Progressively Folded cis-Acting mRNA Elements Preceding Short uORFs. PLoS Genet. 7, e1002137 (2011).

73. Unbehaun, A., Borukhov, S. I., Hellen, C. U. T. & Pestova, T. V. Release of initiation factors from 48S complexes during ribosomal subunit joining and the link between establishment of codon-anticodon base-pairing and hydrolysis of eIF2-bound GTP. Genes Dev. 18, 3078–3093 (2004).

74. Kolupaeva, V. G., Unbehaun, A., Lomakin, I. B., Hellen, C. U. T. & Pestova, T. V. Binding of eukaryotic initiation factor 3 to ribosomal 40S subunits and its role in ribosomal dissociation and anti-association. RNA 11, 470–486 (2005).

75. Bohlen, J., Fenzl, K., Kramer, G., Bukau, B. & Teleman, A. A. Selective 40S Footprinting Reveals Cap-Tethered Ribosome Scanning in Human Cells. Mol. Cell 79, 561–574 (2020).

76. Firczuk, H. et al. An *in vivo* control map for the eukaryotic mRNA translation machinery. Mol. Syst. Biol. 9, 635 (2013).

77. Von Der Haar, T. & McCarthy, J. E. G. Intracellular translation initiation factor levels in *Saccharomyces cerevisiae* and their role in cap-complex function. Mol. Microbiol. 46, 531–544 (2002).

78. Shu, X. E., Mao, Y., Jia, L. & Qian, S.-B. Dynamic eIF3a O-GlcNAcylation controls translation reinitiation during nutrient stress. Nat. Chem. Biol. 18, 134–141 (2022).

79. Gao, X. et al. The proportional scaling of mRNA and ribosome concentrations controls eukaryotic cell growth. Nat. Cell. Biol. 28, 1901–1912 (2026).

80. Livingston, N. M. et al. Bursting translation on single mRNAs in live cells. Mol. Cell 83, 2276–2289 (2023).

81. Acker, M. G., Kolitz, S. E., Mitchell, S. F., Nanda, J. S. & Lorsch, J. R. Reconstitution of Yeast Translation Initiation. Methods Enzymol. 430, 111–145 (2007).

82. Wang, J. et al. eIF5B gates the transition from translation initiation to elongation. Nature 573, 605–608 (2019).

83. Gentry, R. C. et al. The mechanism of mRNA cap recognition. Nature 637, 736–743 (2024).

84. Liu, X., Schuessler, P. J., Sahoo, A. & Walker, S. E. Reconstitution and analyses of RNA interactions with eukaryotic translation initiation factors and ribosomal preinitiation complexes. Methods 162–163, 42–53 (2019).

85. Zhou, Z. et al. Genetically Encoded Short Peptide Tags for Orthogonal Protein Labeling by Sfp and AcpS Phosphopantetheinyl Transferases. ACS Chem. Biol. 2, 337–346 (2007).

86. Gnügge, R., Reginato, G., Cejka, P. & Symington, L. S. Sequence and chromatin features guide DNA double-strand break resection initiation. Mol. Cell 83, 1237–1250.e15 (2023).

87. Schindelin, J. et al. Fiji: an open-source platform for biological-image analysis. Nat Methods 9, 676–682 (2012).

88. Edelstein, A., Amodaj, N., Hoover, K., Vale, R. & Stuurman, N. Computer Control of Microscopes Using µManager. Curr. Protoc. Mol. Biol. 92, (2010).

89. Gentry, R. C., Leon Hernandez, K., Gonzalez Jr., R. L. & Kinz-Thompson, C. D. Extending conventional TIRF microscopy to image single molecules in micromolar analyte backgrounds. Preprint at 10.64898/2026.08.24.746893 (2026).

90. Martins, J. P. et al. Liquid–Liquid Equilibria of an Aqueous Two-Phase System Containing Poly(ethylene) Glycol 1500 and Sulfate Salts at Different Temperatures. J. Chem. Eng. Data 53, 238–241 (2008).

91. Verma, A. R., Ray, K. K., Bodick, M., Kinz-Thompson, C. D. & Gonzalez, R. L. Increasing the accuracy of single-molecule data analysis using tMAVEN. Biophys. J. 123, 2765–2780 (2024).

92. Bronson, J. E., Fei, J., Hofman, J. M., Gonzalez, R. L. & Wiggins, C. H. Learning Rates and States from Biophysical Time Series: A Bayesian Approach to Model Selection and Single-Molecule FRET Data. Biophys. J. 97, 3196–3205 (2009).

